# Parkinson’s disease-associated VPS35 D620N alters antigen-presentation machinery, inflammatory responses, and lipid homeostasis in human iPSC-derived microglia

**DOI:** 10.64898/2026.12.04.771434

**Authors:** Ioanna Boumpoureka, Sophie Le Bars, Nicolas Casadei, Maria Tziortziou, Alexia Tiberi, Anne Grünewald, Enrico Glaab, George D. Mellick, Wim Vandenberghe, Vyron Gorgogietas, Rejko Krüger

## Abstract

**Background:** The D620N mutation in VPS35, a core component of the retromer complex, causes autosomal dominant Parkinson’s disease (PD) and is the only VPS35 variant with confirmed pathogenicity. Although VPS35 D620N has been associated with altered endosomal trafficking and increased LRRK2 kinase activity, its consequences for human microglial function remain poorly understood. Here, we provide, to our knowledge, the first molecular and functional characterization of VPS35 D620N in human patient-derived microglia-like cells.

**Methods:** We generated induced pluripotent stem cell-derived microglia-like cells (iMGL) from a VPS35 D620N patient and an isogenic control. Transcriptomic, proteomic, and lipidomic analyses were integrated with functional assays under basal conditions and following LPS+IFNγ stimulation. Identified cellular and molecular signatures of altered inflammatory response were subsequently validated in a second, independent VPS35 D620N patient-derived model, while pharmacological LRRK2 kinase inhibition and LRRK2 G2019S iMGL were used to investigate the contribution of LRRK2 signaling and potential shared phenotypes.

**Results:** VPS35 D620N iMGL exhibited impaired phagocytic capacity, while unbiased integration of transcriptomic and proteomic data identified a coordinated reduction in HLA class II antigen-processing and presentation machinery, which was subsequently validated at the transcript, intracellular protein, and cell-surface levels. Reduced HLA-DR expression was further confirmed in an independent D620N line and was also observed in iMGL derived from a patient carrying the LRRK2 G2019S mutation. Inflammatory stimulation revealed morphological changes, enhanced NF-κB activation and cytokine secretion, as well as altered lipid homeostasis characterized by sphingolipid accumulation and increased lipid droplet formation in D620N iMGL. Despite increased LRRK2 kinase activity in D620N iMGL, pharmacological inhibition failed to rescue HLA-DR levels and cytokine secretion.

**Conclusions:** VPS35 D620N disrupts multiple aspects of physiological microglial function, combining constitutive abnormalities with increased responses to inflammatory stimulation. Our findings identify altered HLA class II expression as a potentially shared phenotype across distinct genetic forms of PD and suggest that microglial dysfunction associated with VPS35 D620N involves mechanisms that extend beyond LRRK2 kinase hyperactivation.

## Introduction

Parkinson’s disease (PD) is the fastest growing neurological disorder worldwide and is characterized by the loss of dopaminergic neurons in the substantia nigra pars compacta and the accumulation of α-synuclein-containing Lewy bodies (1). Although PD has traditionally been studied primarily in the context of neuronal dysfunction, increasing evidence implicates neuroinflammation and altered microglial activity in disease pathogenesis (2). Microglia, the resident immune cells of the central nervous system, contribute to tissue homeostasis through the clearance of cellular debris, surveillance of the local environment, and regulation of inflammatory responses. In PD, activated microglia have been observed in affected brain regions, where they increase in number, adopt an amoeboid morphology, and show a pro-inflammatory transcriptional profile (3,4). Moreover, experimental studies have implicated both innate and adaptive immune pathways in disease pathogenesis, including microglial antigen presentation and T-cell responses to α-synuclein (5,6). Importantly, microglial dysfunction may involve not only excessive inflammatory signaling but also impaired clearance mechanisms and altered cellular homeostasis (7). Understanding how PD-associated genetic mutations affect microglial functions may therefore provide insight into mechanisms contributing to neurodegeneration.

Among the genetic causes of PD, *VPS35* has highlighted the importance of endosomal trafficking in disease pathogenesis. The heterozygous D620N mutation in *VPS35* was identified as a cause of autosomal dominant, late-onset PD (8,9), and remains the only *VPS35* variant with confirmed pathogenicity (10). VPS35 is the core component of the retromer complex, which, together with VPS26, VPS29 and auxiliary sorting nexins, regulates the sorting and retrieval of transmembrane cargo from endosomes to the *trans*-Golgi network and the plasma membrane (11,12). The D620N mutation has been associated with defects in retromer-dependent trafficking, including impaired interactions with the WASH complex and altered endosomal cargo sorting (13,14). In addition to its effects on intracellular trafficking, VPS35 D620N has been shown to increase LRRK2 kinase activity, resulting in enhanced phosphorylation of downstream RAB GTPases (15). Together, these findings suggest that VPS35 D620N may exert both loss- and gain-of-function effects through distinct molecular pathways. However, the relative contribution of these mechanisms to cellular dysfunction, and whether they act independently or converge on shared pathological processes, remains poorly understood.

Although VPS35 has been extensively investigated in neuronal models of PD, its role in microglia remains comparatively understudied. Microglia rely heavily on endolysosomal trafficking to perform essential functions, including phagocytosis, degradation of internalized material, receptor recycling, and antigen processing. Emerging evidence suggests that VPS35 contributes to several of these processes. Microglial VPS35 deficiency has been associated with impaired amyloid-β phagocytosis and altered microglial responses in a mouse model of Alzheimer’s disease (16). Furthermore, VPS35 depletion was identified as a genetic perturbation promoting lipid droplet accumulation in the murine microglial cell line BV2 (17), while more recent work has implicated VPS35 in the regulation of lipid metabolism and inflammatory responses through RAB7-associated mechanisms in primary murine microglia (18). Together, these findings suggest that VPS35 is important for maintaining microglial homeostasis. However, most available evidence comes from VPS35 depletion or experimental models outside the context of PD-associated mutations. Whether the heterozygous VPS35 D620N mutation produces comparable abnormalities in human microglia, and how it influences their responses to inflammatory challenges, remains unknown.

In this study, we investigated the molecular and functional consequences of VPS35 D620N in human induced pluripotent stem cell-derived microglia-like cells (iMGL) generated from a male PD patient and an isogenic gene-corrected control. By combining transcriptomic, proteomic, and lipidomic analyses with functional assays, we aimed to characterize the effects of the mutation on microglial homeostasis and immune function. We examined cells under basal conditions and following inflammatory stimulation with LPS and IFNγ to determine whether VPS35 D620N alters microglial responses to inflammatory challenges. Selected findings were further validated in an independent VPS35 D620N patient-derived iMGL line. Furthermore, we assessed the contribution of LRRK2 kinase activity through pharmacological inhibition and included patient-derived iMGL carrying the PD-associated LRRK2 G2019S mutation to investigate whether distinct genetic forms of PD share alterations in microglial immune functions. Together, these approaches allowed us to investigate how VPS35 D620N affects human microglial function and whether its consequences extend beyond altered LRRK2 kinase signaling.

We identified multiple aspects of microglial function affected by VPS35 D620N, including impaired phagocytic capacity, reduced HLA class II expression and antigen-processing machinery, exaggerated inflammatory responses, and altered lipid homeostasis following stimulation. We also observed increased LRRK2 kinase activity, although pharmacological inhibition failed to normalize HLA-DR levels and excessive cytokine secretion, suggesting that enhanced LRRK2 signaling alone cannot account for the observed dysfunctions. Finally, reduced HLA class II expression was also observed in LRRK2 G2019S iMGL, suggesting that alterations in this pathway may represent a shared feature across distinct genetic forms of PD. Together, these findings provide new insights into the molecular and functional consequences of VPS35 D620N in human microglia and highlight the potential contribution of microglial dysfunction to genetically linked PD.

## Materials and Methods

### Cell lines

All induced pluripotent stem cell (iPSC) lines used in this study are listed in **Table 1**. The main VPS35 D620N line used throughout this study was derived from a Flemish male PD patient carrying the heterozygous VPS35 c.1858G>A (D620N) mutation and was compared with its isogenic gene-corrected control (GC) (19). Selected findings were validated in a second, independent VPS35 D620N line, derived from a male PD patient (LCSBi001-A) (20,21), and its isogenic control (LCSBi001-A-2) (22). In addition, iMGL carrying the LRRK2 G2019S mutation (STBCi004-A, also known as SFC832-03-19; RRID:CVCL_RB34), derived from a female PD patient carrying the heterozygous LRRK2 c.6055G>A (G2019S) mutation (23), were compared with the isogenic gene-corrected line from the same donor (STBCi004-B-1, LRRK2^WT/WT).

**Table 1.** Patient-derived iPSC lines used in this study.

|  | **Patient information** | **Cell lines** |
|---|---|---|
| **VPS35 models** | Sex: Male<br>Age of disease onset: 55 years old<br>Age at the biopsy: 62 years old<br>Symptoms: tremor, rigidity, bradykinesia, hypomimia, aprosodia, depression | Mutant cell line (**D620N**)<br>Identifier: Not registered, described in Manders et al., 2026<br>Mutation: Heterozygous c.1858G>A (p.D620N) VPS35 |
|  |  | Isogenic control (**GC**)<br>Identifier: Not registered, described in Manders et al., 2026<br>Modification: CRISPR/Cas9 mutation correction |
|  | Sex: Male<br>Age of disease onset: 59 years old<br>Age at the biopsy: 76 years old<br>Symptoms: tremor, postural hypotension, anxiety, depression | Mutant cell line (**D620N_2**)<br>Identifier: LCSBi001-A (RRID:CVCL_YD64)<br>Mutation: Heterozygous c.1858G>A (p.D620N) VPS35 |
|  |  | Isogenic control (**GC_2**)<br>Identifier: LCSBi001-A-2<br>Modification: CRISPR/Cas9 mutation correction |
| **LRRK2 model** | Sex: Female<br>Age at the biopsy: 77<br>Age of disease onset and symptoms: N/A | Mutant cell line (**LRRK2-G2019S**)<br>Identifier: STBCi004-A (RRID:CVCL_RB34)<br>Mutation: Heterozygous c.6055G>A (p.G2019S) LRRK2 |
|  |  | Isogenic control (**LRRK2-GC**)<br>Identifier: STBCi004-B-1 (RRID:CVCL_A8X1)<br>Modification: CRISPR/Cas9 mutation correction |

All cell lines in **Table 1** have undergone quality control, including karyotyping, STR profiling, assessment of pluripotency and trilineage differentiation potential, and routine mycoplasma testing, and are registered in the Human Pluripotent Stem Cell Registry (hPSCreg) and/or described in peer-reviewed publications.

iPSCs were maintained in mTeSR Plus (STEMCELL Technologies) on Matrigel-coated plates (Corning) at 37 °C and 5% CO₂ in a humidified atmosphere and passaged weekly as clumps with 0.5 mM EDTA in PBS. All donors gave written informed consent. The lines were derived under the ethical approvals described in the original publications, and their use in this study was approved by CNER #201411/05: “Disease modeling of Parkinson’s disease using patient-derived fibroblasts and induced pluripotent stem cells” (DiMo-PD).

### Differentiation of iPSC-derived microglia-like cells (iMGL)

iPSCs were differentiated into microglia-like cells (iMGL) as previously described (24,25) (**Fig. 1A**). Briefly, iPSCs were seeded into AggreWell 800 plates (STEMCELL Technologies) in mTeSR Plus supplemented with BMP4 (50 ng/ml), VEGF (50 ng/ml), and SCF (20 ng/ml) to form embryoid bodies (EBs). After 7 days, EBs were transferred to T75 flasks in myeloid differentiation medium (X-VIVO 15, Lonza) supplemented with IL-3 (25 ng/ml) and M-CSF (100 ng/ml), plus 1% GlutaMAX and 0.1% 2-mercaptoethanol. From approximately week 4, macrophage/microglia precursors released into the supernatant were harvested weekly and plated in PhenoPlate 96-well microplates (black, optically clear bottom, tissue-culture treated; Revvity) at 5 × 10⁴ cells per well for imaging, in 12-well plates at 3 × 10⁵ cells per well for RNA extraction, and in 6-well plates at 1 × 10⁶ cells per well for protein and lipid extraction. Precursors were then differentiated for 10 days in Advanced DMEM/F12 with N2 supplement containing IL-34 (100 ng/ml) and GM-CSF (10 ng/ml). Precursor-producing cultures were maintained for up to 6 months. All mutant cell lines and their isogenic controls were differentiated in parallel, in n ≥ 3 independent differentiations.

**Figure 1.**
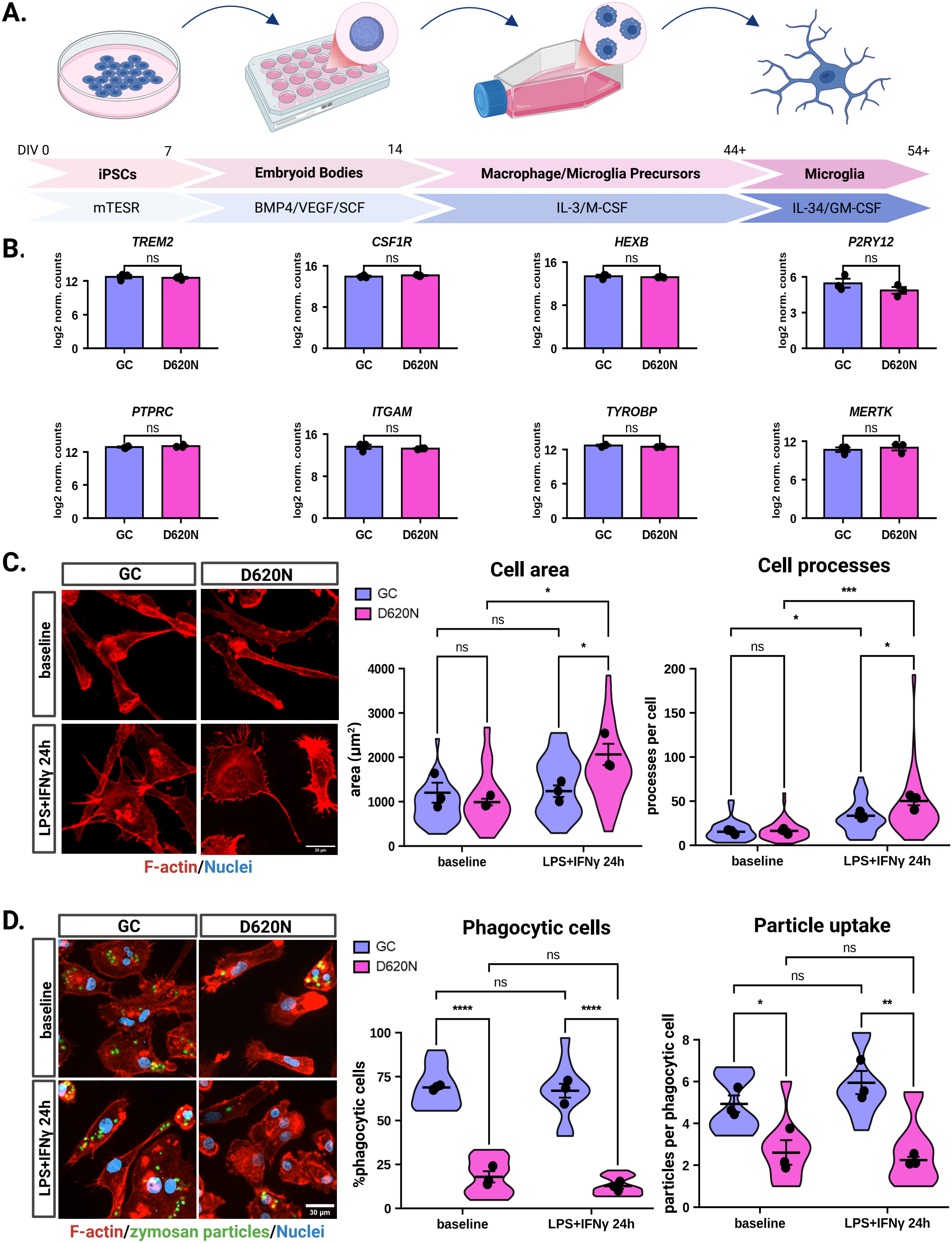
VPS35 D620N iMGL differentiate efficiently but exhibit altered morphology and reduced phagocytic capacity. **(A)** Schematic overview of the protocol used to differentiate iPSCs into microglia-like cells (iMGL). DIV, days in vitro. **(B)** Expression of selected microglial and myeloid markers in gene-corrected control (GC) and VPS35 D620N iMGL, measured by bulk RNA sequencing (log2-normalised counts; mean ± SEM, n = 3 differentiations; ns, FDR ≥ 0.1, DESeq2). **(C)** Representative images and quantification of cell area and number of processes in GC and D620N iMGL under basal conditions and after 24 h of LPS+IFNγ. Cells were stained with phalloidin (F-actin, red) and Hoechst (nuclei, blue), and morphology was quantified with the Microglia Morphometry plugin in Fiji. Scale bar, 30 µm. **(D)** Representative images and quantification of phagocytosis of fluorescent zymosan particles (green) by GC and D620N iMGL under basal conditions and after 24 h of LPS+IFNγ; F-actin, red; nuclei, blue. The percentage of phagocytic cells (cells with at least one particle) and the number of particles per phagocytic cell were quantified. Scale bar, 30 µm. Statistics: In C and D, violins show individual cells and fields, respectively; dots show the means of n = 3 independent differentiations; bars show mean ± SEM of differentiation means. Statistics were performed on differentiation means by two-way ANOVA with Tukey’s multiple comparisons test; outliers in C were identified by ROUT (Q = 1%). *P < 0.05, **P < 0.01, ***P < 0.001, ****P < 0.0001; ns, not significant.

### Stimulation and treatments

On day 9 of differentiation, iMGL were stimulated with LPS from *Escherichia coli* O26:B6 (1X, 5 µg/ml; eBioscience LPS Solution, Thermo Fisher Scientific) together with recombinant human IFNγ (20 ng/ml; Gibco, 300-02) for 24 h, or for a shorter duration of 30 min to assess acute NF-κB p65 nuclear translocation, or 3 h for gene expression analysis by RT-qPCR. Where indicated, the LRRK2 kinase inhibitor MLi-2 (100 nM; Tocris) was added for 24 h, alone or together with LPS+IFNγ. Conditioned medium was collected after 24 h for cytokine measurements, and cells were processed for imaging, RNA, protein, or lipid analysis as described below.

### LDH cytotoxicity assay

Cytotoxicity was assessed using the LDH Blue Cytotoxicity Assay Kit (Cat# rep-ldhv2-1; InvivoGen) according to the manufacturer’s instructions. GC and VPS35 D620N iMGL were treated as described above and culture supernatants were collected and centrifuged at 300 g for 3 min to remove cells and debris. Lactate dehydrogenase (LDH) release was measured using the kit’s colorimetric assay. Cytotoxicity was expressed as a percentage relative to the maximum LDH release obtained from lysed cells (positive control).

### Morphometric analysis

iMGL were left unstimulated or stimulated with LPS+IFNγ for 24 h, fixed with 4% PFA for 15 min at room temperature (RT), and permeabilised with 0.1% Triton X-100 in PBS for 30 min at RT. Cells were stained with Phalloidin-iFluor 555 (1:1000 in PBS; Cat# 100-0853; Stem Cell Technologies) for 30 min at RT, and nuclei were counterstained with Hoechst 33342 (20 µg/ml; Thermo Fisher Scientific). After three washes with PBS, z-stacks (23 planes, 1 µm step) were acquired on a Zeiss Cell Observer SD spinning-disk confocal microscope (Yokogawa CSU) with a Plan-Apochromat 40×/1.4 oil objective and a Hamamatsu ORCA-Flash4.0 camera, using ZEN 2.6 (blue edition). Maximum-intensity projections were generated in Fiji (RRID:SCR_002285).

Cells were segmented semi-automatically with the “Microglia Segmentation and Tracking” command of the Microglia Morphometry plugin (26), and shape features were extracted with the “Measure Microglia Morphometry” command. Cell area (µm²) was used as a measure of cell size, and the number of branch points of the cell skeleton as a measure of process complexity (shown as “cell processes”). Outliers were identified and excluded with the ROUT method (Q = 1%).

### Phagocytosis assay

iMGL were left unstimulated or stimulated with LPS+IFNγ for 24 h and then incubated with non-opsonized Alexa Fluor 488-conjugated zymosan A BioParticles (*S. cerevisiae*; Cat# Z23373; Thermo Fisher Scientific) at approximately 2 particles per cell for 45 min at 37 °C. Cells were washed three times with PBS to remove unbound particles, then fixed, permeabilised, and stained with Phalloidin-iFluor 555 and Hoechst 33342 as described above. Z-stacks (33 planes, 1 µm step) were acquired on the Zeiss Cell Observer SD spinning-disk confocal microscope with an LCI Plan-Neofluar 25×/0.8 water-immersion objective, and maximum-intensity projections were generated in Fiji. Phagocytosis was quantified by manual counting in Fiji. A cell was scored as phagocytic if it contained at least one zymosan particle, and the number of particles per phagocytic cell was counted; because the particles were large and well separated, individual particles could be counted directly.

### Membrane HLA-DR immunostaining

To label cell-surface HLA-DR, iMGL were treated with DMSO, MLi-2, LPS+IFNγ, or LPS+IFNγ with MLi-2 for 24 h, and plasma membranes were labelled in live cells with CellMask Deep Red Plasma Membrane Stain (Invitrogen; 1:2000) for 30 min at 37 °C. After washing with PBS, cells were fixed with 4% PFA for 15 min at RT and, without permeabilisation, blocked in 1% BSA in PBS for 30 min at RT. Cells were then incubated overnight at 4 °C with a rabbit polyclonal anti-HLA-DRB1 antibody (Proteintech; 1:200 in PBS) (**Table S1**) raised against the extracellular domain of HLA-DRB1 (residues 31–227). Because the epitopes are extracellular and the cells were not permeabilised, only HLA-DR molecules at the cell surface were labelled. The next day, cells were washed three times with PBS and incubated with Alexa Fluor 488 goat anti-rabbit IgG (H+L) (Invitrogen; 1:500) together with Hoechst 33342 (20 µg/ml) for 2 h at RT. Plates were imaged on the same day to limit CellMask fading, on a Yokogawa CV8000 high-content imaging system with a 60× water-immersion objective [UPLSAPO 60×W, NA 1.2]. Images were acquired as z-stacks (6 planes, 1 µm step; pixel size 0.108 µm), shading-corrected, maximum-intensity projected and analysed in CellProfiler 4.2.8. Nuclei were identified from the Hoechst channel (global Otsu threshold, diameter 60–250 pixels; nuclei touching the image border were excluded), and cell boundaries were identified by propagation from the nuclei on the CellMask channel (global minimum cross-entropy threshold). Objects larger than 350,000 pixels were excluded as segmentation errors, and the mean HLA-DR fluorescence intensity per cell was measured.

### NF-κB p65 immunostaining and nuclear translocation analysis

iMGL were left unstimulated or stimulated with LPS+IFNγ for 30 min, fixed with 4% PFA for 15 min at RT, and permeabilised and blocked with 0.1% Triton X-100 and 1% BSA in PBS for 30 min at RT. Cells were incubated overnight at 4 °C with anti-NF-κB p65 (Cell signaling; 1:200) (**Table S1**), washed three times with PBS, and incubated with an Alexa Fluor 488-conjugated secondary antibody (Invitrogen; 1:500) (**Table S1**) and Hoechst 33342 (20 µg/ml) for 2 h at RT. Images were acquired on a Zeiss Axio Observer.Z1 widefield microscope with a Plan-Apochromat 20×/0.8 objective, Colibri LED illumination, and an AxioCam MR R3 camera (pixel size 0.32 µm) using ZEN 3.7 (blue edition). In Fiji, nuclei were outlined from the Hoechst channel and whole cells were outlined manually from the p65 signal, and the mean p65 intensity was measured in each compartment. Nuclear p65 was reported as mean nuclear intensity and as the ratio of nuclear to whole-cell mean intensity.

### LAMP1 and VPS35 immunostaining

Live untreated and LPS+IFNγ-treated iMGL were loaded with CFSE 1:1000 (Cat# 423801; Biolegend) for 15 min at 37 °C and washed. Afterwards, cells were fixed with 4% PFA for 15 min at RT, permeabilised and blocked with 0.1% Triton X-100 and 1% BSA in PBS for 30 min at RT, and incubated overnight at 4 °C with mouse anti-LAMP1 (DSHB; 1:200) or mouse anti-VPS35 (Santa Cruz Biotechnology; 1:200) (**Table S1**). After three PBS washes, cells were incubated with 1:500 Alexa Fluor 647 goat anti-mouse IgG (Invitrogen) and Hoechst 33342 (20 µg/ml) for 2 h at RT. Plates were imaged on the Yokogawa CV8000 with a 60× water-immersion objective; images were acquired as z-stacks (6 planes, 1 µm step; pixel size 0.108 µm), shading-corrected and maximum-intensity projected. In CellProfiler, nuclei were identified from the Hoechst channel (global Otsu threshold, diameter 80–250 pixels; nuclei touching the image border were excluded), and the integrated LAMP1 or VPS35 intensity of each field was measured. Relative protein abundance was expressed as integrated intensity per field divided by the number of nuclei in that field.

### BODIPY staining

iMGL were left unstimulated or stimulated with LPS+IFNγ for 24 h and fixed with 4% PFA for 15 min at RT. Without permeabilisation, cells were incubated with PBS containing BODIPY 493/503 (1 µg/ml; Cat# D3922; Invitrogen), Phalloidin-iFluor 647 (1:1000; Cat# 100-0854, Stem Cell Technologies) and Hoechst 33342 (20 µg/ml) for 30 min at RT, then washed three times with PBS. Plates were imaged on the Yokogawa CV8000 with a 20× objective [UPLSAPO 20×, NA 0.75]; images were acquired as z-stacks (7 planes, 2 µm step; pixel size 0.32 µm), shading-corrected, maximum-intensity projected, and analysed in CellProfiler. Nuclei were identified from the Hoechst channel (adaptive Otsu threshold, diameter 30–135 pixels; nuclei touching the image border were excluded), cell boundaries were identified by propagation from the nuclei on the phalloidin channel (global minimum cross-entropy threshold), and the cytoplasm was defined as the cell minus the nucleus. BODIPY-positive pixels were identified with a fixed intensity threshold (0.05, on a 0–1 scale), applied identically to all images, and the fraction of the cytoplasmic area occupied by BODIPY-positive pixels was calculated per cell. Results were consistent at thresholds of 0.035 and 0.065. Cells in which ≥1% of the cytoplasm was BODIPY-positive were classified as lipid droplet-positive.

### SDS gel electrophoresis and Western blotting

iMGL were lysed in RIPA buffer (Cat# 9806; Cell signaling Technology) supplemented with Halt protease and phosphatase inhibitor cocktail (Cat# 78442; Thermo Fisher Scientific) for 1 h on ice and subsequently sonicated (4 cycles, 10 sec on, 30 sec off). Protein concentration was determined with the Pierce BCA Protein Assay Kit (Cat# #23227; Thermo Fisher Scientific). Lysates (10 µg protein) were mixed with NuPAGE LDS sample buffer (Invitrogen), heated at 90 °C for 5 min, and separated on NuPAGE 4–12% Bis-Tris gels (Invitrogen) in NuPAGE MES SDS running buffer (Invitrogen) at 100 V constant. Proteins were transferred to nitrocellulose membranes by wet transfer (350 mA, 70 min). Membranes were blocked in 5% non-fat milk in TBS-T for 1 h at RT with shaking and incubated overnight at 4 °C with primary antibodies (**Table S1**) diluted in 5% milk or 5% BSA in TBS-T, according to the manufacturers’ recommendations. After three 10-min washes in TBS-T, membranes were incubated with HRP-conjugated secondary antibodies (**Table S1**) for 2 h at RT and washed again three times for 10 min in TBS-T. Signal was developed with Amersham ECL Select Western Blotting Detection Reagent (Cat# GERPN2235; Cytiva) and imaged on a LI-COR Odyssey XF imaging system. Band intensities were quantified by densitometry in Fiji.

### RNA extraction and quantitative PCR

Total RNA was extracted from 3 × 10⁵ iMGL per well with the RNeasy Mini Kit (Cat# 74104; Qiagen) according to the manufacturer’s instructions. cDNA was synthesised from 10 µl RNA in a 20 µl reaction with the High-Capacity cDNA Reverse Transcription Kit (Cat# 4368814; Applied Biosystems) according to the manufacturer’s instructions and afterwards diluted 1:10 in nuclease-free water. qPCR was performed on a LightCycler 480 II (Roche Diagnostics) with PowerTrack SYBR Green Master Mix (Thermo Fisher Scientific), using 2 µl diluted cDNA per 10 µl reaction in technical duplicates. Cycling conditions were 95 °C for 2 min, followed by 40 cycles of 95 °C for 15 s and 60 °C for 60 s. Primer sequences are listed in **Table S2**. Relative expression was calculated with the 2^−ΔΔCt method.

### Cytokine measurements

iMGL were plated at 1 × 10⁵ cells per well in 12-well plates and treated as indicated for 24 h. Conditioned medium was collected, centrifuged at 300 g for 3 min to remove cells and debris, and stored at −80 °C until analysis. TNF-α and IL-10 were measured with the Lumit Human TNF-α (Cat# W6050; Promega) and Lumit Human IL-10 (Cat# W6070; Promega) Immunoassays according to the manufacturer’s instructions, using 50 uL of 1:4 diluted medium per well in technical duplicates. Luminescence was read on a Cytation 5 multimode reader (Agilent BioTek), and concentrations were calculated from a standard curve of recombinant protein run on each plate.

### Label-free quantitative proteomics

Dry pellets of 1 × 10⁶ iMGL per sample (12 samples: GC and D620N, unstimulated or stimulated with LPS+IFNγ for 24 h; n = 3 independent differentiations) were sent to Creative Proteomics (Shirley, NY, USA) for label-free quantitative proteomics. Pellets were solubilised, and proteins were separated by SDS-PAGE on a 12% gel and silver-stained. The gel lane of each sample was excised, cut into 1 mm³ pieces, and destained. Proteins were reduced with 10 mM dithiothreitol for 1 h at 56 °C, alkylated with 50 mM iodoacetamide for 30 min at RT in the dark, and digested in-gel overnight with trypsin (Promega) at 37 °C. Peptides were extracted with 50 mM ammonium bicarbonate/acetonitrile (1:2, v/v) and 0.1% trifluoroacetic acid, dried, and resuspended in 0.1% formic acid.

Peptides (1 µg) were analysed on an UltiMate 3000 nano UHPLC system coupled to a Q Exactive HF mass spectrometer with a nanospray ion source (Thermo Fisher Scientific). Peptides were loaded on a PepMap C18 trap column (100 µm × 2 cm, 5 µm, 100 Å) and separated on a PepMap C18 analytical column (75 µm × 50 cm, 2 µm, 100 Å) at 250 nl/min, with mobile phase A (0.1% formic acid in water) and B (0.1% formic acid in 80% acetonitrile), using a gradient of 2–8% B over 3 min, 8–20% B over 56 min, 20–40% B over 37 min and 40–90% B over 4 min. Data were acquired in data-dependent mode. Full MS scans (m/z 300–1,650) were acquired at a resolution of 60,000 (at m/z 200) with an AGC target of 3 × 10⁶. The 20 most intense precursors were fragmented by higher-energy collisional dissociation (normalised collision energy 28%, isolation window 1.4 Th), and MS/MS spectra were acquired at a resolution of 15,000 with an AGC target of 1 × 10⁵ and a maximum injection time of 19 ms. Unassigned, singly charged, and > 6+ precursors were excluded, and dynamic exclusion was set to 30 s.

Raw files were searched with MaxQuant 1.6.2.6 against the human UniProt database (Swiss-Prot and TrEMBL), with trypsin specificity and up to two missed cleavages, carbamidomethylation of cysteine as a fixed modification, methionine oxidation as a variable modification, mass tolerances of 10 ppm (precursor) and 0.02 Da (fragment), and a false discovery rate of 1% at the peptide and protein level. In total, 2,509 protein groups were identified. Summed protein intensities were normalised by the facility to equal total intensity across samples.

Downstream analysis was performed in R with the proteoDA package. Protein groups without a UniProt identifier were removed, zero intensities were treated as missing, and proteins quantified in at least two of three replicates in at least one group were retained (1,926 proteins). Intensities were log2-transformed, and no imputation was performed. Differential abundance was tested with limma using a model without intercept (∼0 + group), with contrasts for the effect of LPS+IFNγ in each genotype and for D620N vs GC under each condition. P values were adjusted with the Benjamini–Hochberg method, and proteins with FDR < 0.1 and an absolute fold change > 1.2 were considered differentially abundant.

Functional enrichment analysis was performed with g:Profiler (version e114_eg62_p19_9dc92ac8, database updated on 20 March 2026; Kolberg et al. 2023). Up- and down-regulated proteins were analysed together, against a custom background of all 1,926 quantified proteins. Gene Ontology terms with a Benjamini–Hochberg-adjusted P < 0.05 were considered significantly enriched.

### Untargeted lipidomics

Dry pellets of 1 × 10⁶ iMGL per sample (12 samples: GC and D620N, unstimulated or stimulated with LPS+IFNγ for 24 h; n = 3 independent differentiations) were sent to Creative Proteomics (Shirley, NY, USA). Lipids were extracted with 1.5 ml chloroform:methanol (2:1, v/v) by vortexing for 1 min and grinding for 180 s at 65 Hz, followed by addition of 0.5 ml water and sonication for 30 min at 4 °C. After centrifugation (3,000 rpm, 10 min, 4 °C), the lower organic phase was dried under nitrogen and resuspended in 200 µl isopropanol:methanol (1:1, v/v) containing LPC(12:0) as internal standard (5 µl of 0.14 mg/ml). Samples were centrifuged (12,000 rpm, 10 min, 4 °C), and the supernatant was analysed by LC-MS.

Lipids were separated on an ACQUITY UPLC system (Waters) with an ACQUITY UPLC BEH C18 column (100 × 2.1 mm, 1.7 µm) at 50 °C and a flow rate of 0.3 ml/min. Mobile phase A was acetonitrile:water (60:40, v/v) and mobile phase B acetonitrile:isopropanol (10:90, v/v), both containing 10 mM ammonium formate. The gradient was 30% B for 1 min, 30–100% B from 1 to 10.5 min, 100% B until 12.5 min, and 30% B from 12.51 to 16 min. The autosampler was kept at 4 °C. Mass spectra were acquired on a Q Exactive mass spectrometer (Thermo Fisher Scientific) in positive and negative electrospray ionisation modes (spray voltage 3.0 and 3.2 kV, respectively; heater temperature 300 °C; capillary temperature 350 °C; sheath, auxiliary and sweep gas 45, 15 and 1 arbitrary units; S-lens RF level 30% and 60%). Pooled quality control samples were analysed alongside the study samples. Lipids were identified with LipidSearch (Thermo Fisher Scientific), and intensities were normalised by the facility to the total lipid signal of each sample.

Positive- and negative-mode data were analysed separately in R. Ions corresponding to the same lipid species (different adducts) were merged by averaging their intensities, yielding 730 (positive) and 438 (negative) lipids. Zero values were replaced with one-fifth of the minimum positive value of each lipid, and data were log10-transformed with MetaboAnalystR. Differential abundance was tested with limma for the same four contrasts as the proteomics, with Benjamini–Hochberg correction. Lipids with FDR < 0.1 and fold change > 1.2 were considered differentially abundant, and lipids significant in both ion modes were counted once. For pathway analysis, lipid species were assigned to KEGG pathways through their lipid class, because species-level lipid names are not recognised by KEGG identifiers; the complete class-to-pathway table and the mapped species are provided in **Table S3**. Over-representation of differentially abundant lipids in each pathway was tested with a one-sided Fisher’s exact test against all mapped lipid species as background (n = 1,078), with Benjamini–Hochberg correction; pathways with FDR < 0.05 were considered enriched.

### RNA sequencing

Dry pellets of iMGL 3 × 10⁵ cells per sample (15 samples: GC and D620N, untreated or treated with LPS+IFNγ for 24 h, as well as D620N iMGL treated with LPS+IFNγ and MLi-2; n = 3 independent differentiations) were sent to the Genomics Core Facility of the University of Tübingen (Germany). RNA isolation was performed using the RNeasy Mini Kit (Qiagen) according to the manufacturer’s recommendations, except for the omission of β-mercaptoethanol in buffers, the disruption of samples using Shredder column (Qiagen) and RLT buffer, and the inclusion of the optional RNAse-Free DNase Set. Upon completion of the protocol, the RNA was eluted in 56 µl of RNase-free water.

The concentration of RNA was measured using a Qubit Fluorometric Quantitation and RNA Broad-Range Assay (Thermo Fisher Scientific). The RNA integrity number (RIN) was determined using the Fragment Analyzer 5300 and the Fragment Analyzer RNA kit (Agilent Technologies) and showed good integrity (RIN > 9.3). For library preparation, the mRNA fraction was enriched using polyA capture from 100 ng of total RNA using the NEBNext Poly(A) mRNA Magnetic Isolation Module (NEB). Subsequently, libraries were prepared using the NEB Next Ultra II Directional RNA Library Prep Kit for Illumina and NEBNext UDI UMI (NEB) following the manufacturer’s instructions. To minimize technical batch effects, library preparation was performed using the liquid handler Biomek i7 (Beckman). The library molarity was determined by measuring the library size (approximately 350 bp) using the Fragment Analyzer 5300 and the Fragment Analyzer DNA HS NGS fragment kit (Agilent Technologies) and the library concentration (>5 ng/µl) using Qubit Fluorometric Quantitation and dsDNA High Sensitivity Assay (Thermo Fisher Scientific). The libraries were denatured according to the manufacturer’s instructions, diluted to 270 pM, and sequenced as paired-end 100 bp reads on an Illumina NovaSeq 6000 (Illumina). Sequencing was aimed at achieving a depth > 25 million clusters per sample.

The read quality of RNA-seq data in fastq files was assessed using ngs-bits (ngs-bits_master-2025-12-189-g6287a1cd), to identify sequencing cycles with low average quality, adaptor contamination, or repetitive sequences from PCR amplification. Reads were aligned using STAR v2.7.11b (28) to the GRCh38 and alignment quality was analyzed using ngs-bits and visually inspected in the Integrative Genome Viewer.

Read counts per gene were obtained using Subread v2.1.1 (featureCounts) and raw counts were analysed in iDEP v2.5.0 (29). Genes with at least 0.5 counts per million in at least one sample were retained (17,316 genes; 17,309 with gene symbols were used as the enrichment background). Differential expression was tested with DESeq2 (30), with a single factor coding the five experimental groups (∼0 + group), on all 15 samples, and contrasts extracted for each comparison, including the effects of MLi-2 (D620N iMGL treated with LPS+IFNγ and MLi-2 versus D620N or GC iMGL treated with LPS+IFNγ alone). Genes with a Benjamini–Hochberg FDR < 0.1 and an absolute fold change > 1.2 were considered differentially expressed. The genotype × stimulation interaction was tested separately in iDEP with a factorial DESeq2 model describing the 2 × 2 design (∼genotype + stimulation + genotype:stimulation), using the 12 samples of that design. For PCA, clustering, and heatmaps, counts were transformed to log2 counts per million (edgeR, pseudo-count 4). Functional enrichment was performed with g:Profiler as described for the proteomics, against a custom background of all genes that passed the count filter.

### Integration of transcriptomic and proteomic data

Proteins were matched to RNA-seq genes by gene symbol. After removing protein groups without a gene name (n = 11) and duplicate gene names (n = 15), 1,900 of the 1,926 quantified proteins remained, of which 1,742 (92%) matched a gene tested in the RNA-seq analysis. Genes were considered significant in both datasets if they met the thresholds of each analysis (FDR < 0.1 and absolute fold change > 1.2) and were classified as concordant (same direction of change in D620N vs GC at the RNA and protein level) or discordant (opposite direction). Concordant genes, up- and down-regulated together, were tested for Gene Ontology biological process enrichment with g:Profiler as described above, against a custom background of the 1,742 matched genes. For display, redundant terms with overlapping gene sets were represented by a single term. Principal component analysis was performed on log2 counts per million (RNA-seq) and log2 protein intensities (proteomics).

### Statistical analysis

Statistical analyses of imaging, Western blot, qPCR, and cytokine data were performed in GraphPad Prism v11.1.0. For all analyses, n refers to independent differentiations, and statistical tests were performed on the mean of each differentiation. For imaging data, individual cells or fields are shown as violin plots, with the mean of each differentiation overlaid to create a SuperPlot (31). Experiments with two factors (genotype and stimulation or treatment) were analysed by two-way ANOVA followed by Tukey’s or Šídák’s multiple comparisons test, as indicated in the figure legends. Outliers were identified and excluded with the ROUT method (Q = 1%) where indicated. Data are presented as mean ± SEM, and P < 0.05 was considered significant. Statistical analysis of omics data is described in the corresponding sections.

## Results

### VPS35 D620N iMGL differentiate efficiently but show altered morphology and reduced phagocytosis

To study the effects of VPS35 D620N in human microglia, we used iPSCs derived from a male patient from a Flemish family with autosomal dominant PD. The patient carries the heterozygous VPS35 c.1858G>A (p.D620N) mutation and developed levodopa-responsive PD at the age of 55 (19). Patient-derived iPSCs and their isogenic gene-corrected control (GC; **Table 1**) were differentiated into microglia-like cells (iMGL) using an embryoid body-based protocol, as previously described (24,25) (**Fig. 1A**). D620N and GC iMGL exhibited similar transcript levels of canonical myeloid and microglial genes in bulk RNA sequencing (described in detail below), including *TREM2, CSF1R, HEXB, P2RY12, PTPRC, ITGAM, TYROBP*, and *MERTK*, suggesting that D620N does not impair differentiation efficiency (**Fig. 1B**).

Despite their comparable expression of microglial markers, D620N iMGL exhibited a distinct morphological response to inflammatory stimulation (**Fig. 1C**). At baseline, cell area and the number of processes did not differ between genotypes. Following 24 h of LPS+IFNγ stimulation, both genotypes increased their number of processes, but this response was more pronounced in D620N iMGL (genotype × stimulation interaction, P = 0.032), which displayed significantly more processes than GC iMGL (50.2 vs 33.5 per cell; P = 0.020). Similarly, cell area increased significantly following stimulation only in D620N iMGL (P = 0.013; interaction P = 0.021), resulting in larger cells compared with stimulated GC iMGL (2,064 vs 1,402 µm²; P = 0.048). Consistent with this exaggerated morphological response, several regulators of protrusion formation, including *FSCN1* and *FMNL3*, were more highly expressed in D620N than in GC iMGL after stimulation (**Fig. S1C**). Together, these findings indicate that D620N iMGL undergo more pronounced morphological changes in response to inflammatory stimulation.

We next examined whether the mutation also affected microglial function by assessing the uptake of fluorescent zymosan particles (**Fig. 1D**). The proportion of phagocytic iMGL (cells with at least one particle) was lower in D620N than in GC iMGL, both at baseline (18% vs 69%; P < 0.0001) and after LPS+IFNγ (13% vs 67%; P < 0.0001). Among phagocytic cells, D620N iMGL also carried fewer particles (2.6 vs 5.0 particles per cell at baseline; P = 0.028 and 2.2 vs 6.0 particles per cell following stimulation; P = 0.002). Stimulation affected neither the proportion of phagocytic cells nor the number of particles per cell (two-way ANOVA, stimulation P = 0.21 and P = 0.49, respectively). In line with this, D620N iMGL expressed lower levels of receptors involved in zymosan recognition, including *TLR2* and the mannose receptor *MRC1* under both conditions and Dectin-1 (*CLEC7A*) after stimulation, as well as other phagocytic receptors such as *FCGR2A*, *FCGR2B* and *AXL* (**Fig. S1C**). Thus, unlike the stimulation-dependent morphological changes, the phagocytic impairment of D620N iMGL was already evident under basal conditions and persisted following inflammatory activation.

### Unbiased integration of transcriptomics and proteomics identifies reduced HLA class II antigen presentation machinery in VPS35 D620N iMGL

To investigate the molecular consequences of VPS35 D620N, we performed bulk RNA sequencing and label-free proteomics on GC and D620N iMGL at baseline and after 24 h of LPS+IFNγ stimulation. Samples clustered similarly in both datasets (**Fig. 2A**): the first principal component separated stimulated from unstimulated iMGL (57% and 48% of the variance for the transcriptome and proteome, respectively), as expected given the strong effect of LPS+IFNγ on myeloid cells, while the second component separated D620N from GC iMGL (20% and 11%, respectively). These findings indicate that, although inflammatory stimulation was the dominant source of variation, VPS35 D620N was associated with distinct molecular profiles at both the transcriptomic and proteomic levels.

**Figure 2.**
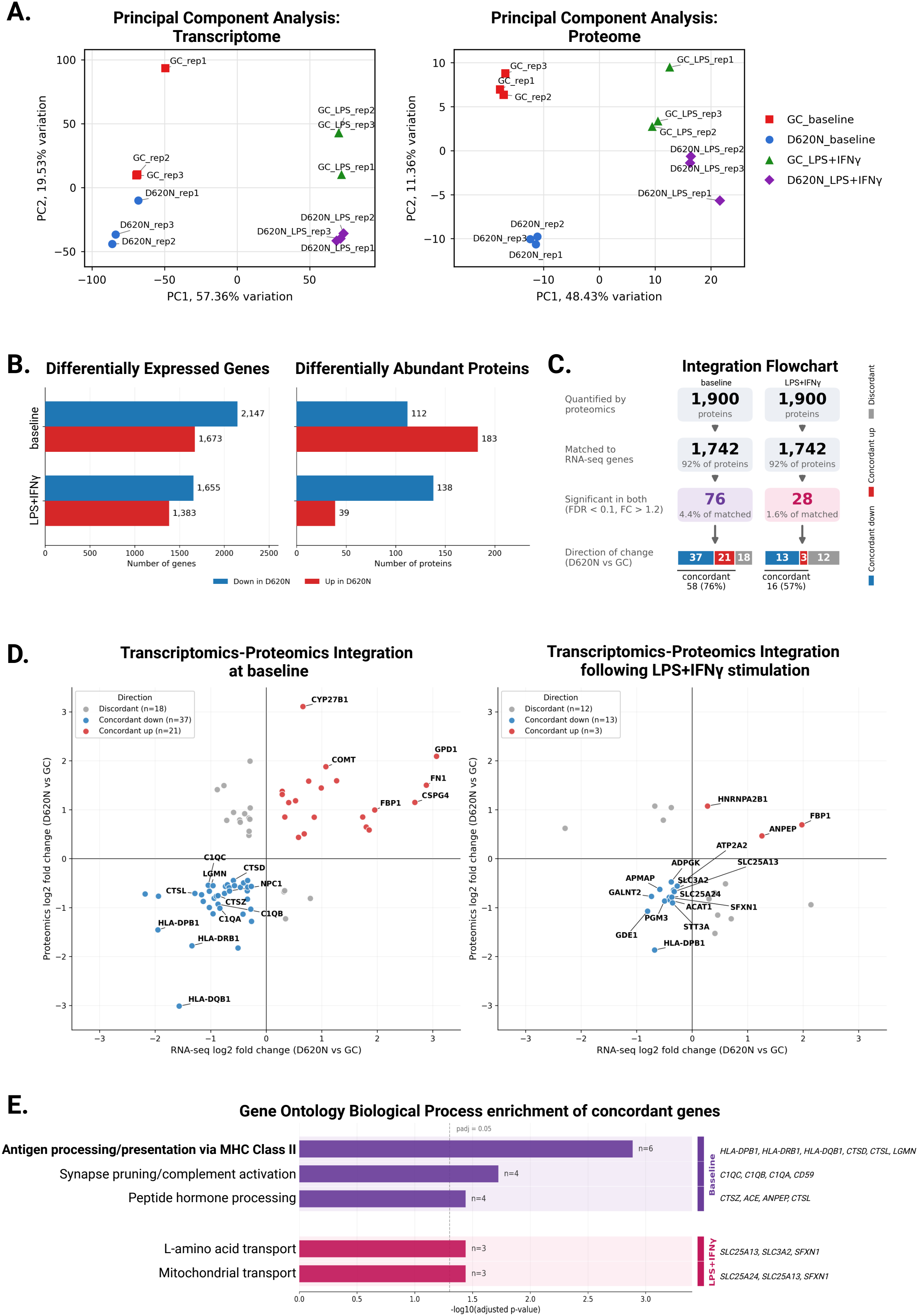
Transcriptomic and proteomic profiling reveals reduced antigen presentation machinery in VPS35 D620N iMGL. **(A)** Principal component analysis of RNA sequencing (left) and label-free proteomics (right) data from GC and D620N iMGL under basal conditions and after 24 h of LPS+IFNγ (n = 3 differentiations per group). **(B)** Number of genes (DESeq2) and proteins (limma) differentially expressed or abundant between D620N and GC iMGL under basal conditions and after LPS+IFNγ (FDR < 0.1, fold change > 1.2); red, higher in D620N; blue, lower in D620N. **(C)** Integration of transcriptomic and proteomic data. Proteins quantified by proteomics were matched to RNA-seq genes by gene symbol, and genes significantly changed in both datasets (FDR < 0.1, fold change > 1.2) were classified as concordant (changed in the same direction) or discordant. **(D)** Log2 fold changes (D620N vs GC) at the RNA (x-axis) and protein (y-axis) level for genes significantly changed in both datasets under basal conditions (left) and after LPS+IFNγ (right). Concordantly increased genes are shown in red, concordantly decreased genes in blue, and discordant genes in grey; selected genes are labelled. **(E)** Gene Ontology Biological Process terms enriched among concordant genes under basal conditions (purple) and after LPS+IFNγ (magenta), with the genes driving each term indicated (g:Profiler; background, 1,742 genes quantified in both datasets; Benjamini–Hochberg-adjusted). The dashed line indicates adjusted P = 0.05; n, number of genes per term.

At baseline, 3,820 genes were differentially expressed between D620N and GC iMGL (1,673 up- and 2,147 down-regulated; FDR < 0.1 and fold change > 1.2), alongside 295 differentially abundant proteins (183 up and 112 down) (**Fig. 2B**). Following LPS+IFNγ stimulation, 3,038 genes (1,383 up, 1,655 down) and 177 proteins (39 up, 138 down) differed between genotypes. Gene ontology analysis showed that differentially expressed genes were enriched for vesicle-mediated transport, actin cytoskeleton organization and autophagy at baseline, and for responses to stress, cytokine production and endocytosis after stimulation, with endosomal and lysosomal compartments among the most enriched cellular components (**Fig. S1A, B**). Differentially abundant proteins were enriched for translation, cellular respiration, and innate immune responses at baseline, and for mitochondrial and respiratory chain components after stimulation (**Fig. S2**).

To identify the most consistent molecular alterations supported by both datasets, we next integrated the transcriptomic and proteomic profiles (**Fig. 2C**). Of 1,900 proteins with a unique gene name, 1,742 (92%) were matched to RNA-seq genes. At baseline, 76 genes (4.4%) were significantly changed in both datasets, of which 58 (76%) changed in the same direction (37 down, 21 up) (**Fig. 2C, D**). Concordantly down-regulated genes included HLA class II genes (*HLA-DRB1*, *HLA-DQB1*, *HLA-DPB1*), lysosomal proteases (*CTSD*, *CTSL*, *LGMN*), and complement C1q components, whereas concordantly up-regulated genes included *COMT*, encoding the dopamine-degrading enzyme catechol-O-methyltransferase, the vitamin D-activating enzyme *CYP27B1*, and *GPD1*, which generates the glycerol backbone of glycerolipids (**Fig. 2D**). Accordingly, concordant genes were enriched for antigen processing and presentation via MHC class II (FDR = 0.0013), synapse pruning and complement activation (FDR = 0.019) and peptide hormone processing (FDR = 0.036) (**Fig. 2E**).

After LPS+IFNγ, fewer genes were significantly altered between genotypes in both datasets (28 genes, 1.6%), of which 16 (57%) were concordant (13 down, 3 up) (**Fig. 2C, D**). *HLA-DPB1* remained reduced in D620N iMGL after stimulation (**Fig. 2D**), although antigen presentation was no longer among the enriched terms. Instead, concordant genes after stimulation were enriched for L-amino acid and mitochondrial transport (FDR = 0.036 for both), including the mitochondrial aspartate–glutamate carrier *SLC25A13*, the ATP-Mg/phosphate carrier *SLC25A24,* and the mitochondrial serine transporter *SFXN1* (**Fig. 2E**). Together, these data identify reduced expression of the MHC class II antigen presentation machinery as a prominent molecular signature of D620N iMGL at baseline, with additional changes in amino acid and mitochondrial transport emerging under inflammatory conditions. In contrast to HLA class II, HLA class I genes and their processing machinery were not reduced, and several were slightly higher in D620N iMGL at baseline (**Fig. S3**).

### VPS35 D620N reduces HLA class II expression, which is not rescued by LRRK2 kinase inhibition

Given the consistent downregulation of MHC class II components at both the transcriptomic and proteomic levels, we examined the HLA class II pathway in more detail (**Fig. 3A**). At baseline, HLA class II genes (*HLA-DRB1*, *HLA-DQB1*, *HLA-DPB1*, *HLA-DRA*), the invariant chain *CD74*, and the lysosomal proteases involved in antigen processing (*CTSL, CTSD, LGMN*) were reduced in D620N iMGL at the RNA level, and most were also reduced at the protein level (**Fig. 3B**). The master regulator of HLA class II transcription, *CIITA*, was also reduced in D620N iMGL at baseline (RNA-seq, FDR = 0.011; **Fig. 3B**), suggesting that altered transcriptional regulation contributes to the reduced expression of HLA class II components. qPCR on the same RNA samples confirmed the reduction of *HLA-DRB1* at baseline (0.28-fold of GC; P = 0.007) and showed a consistent decrease of *CIITA* (genotype effect P = 0.027), and RNA-seq and qPCR fold changes correlated closely for both genes (r = 0.97 across all samples; **Fig. 3C**). After LPS+IFNγ, which induced HLA class II genes in both genotypes, the transcript differences between D620N and GC iMGL were smaller and, except for *HLA-DPB1*, no longer significant after correction for multiple testing, although all HLA class II transcripts remained lower in D620N iMGL (**Fig. 3B, C**).

**Figure 3.**
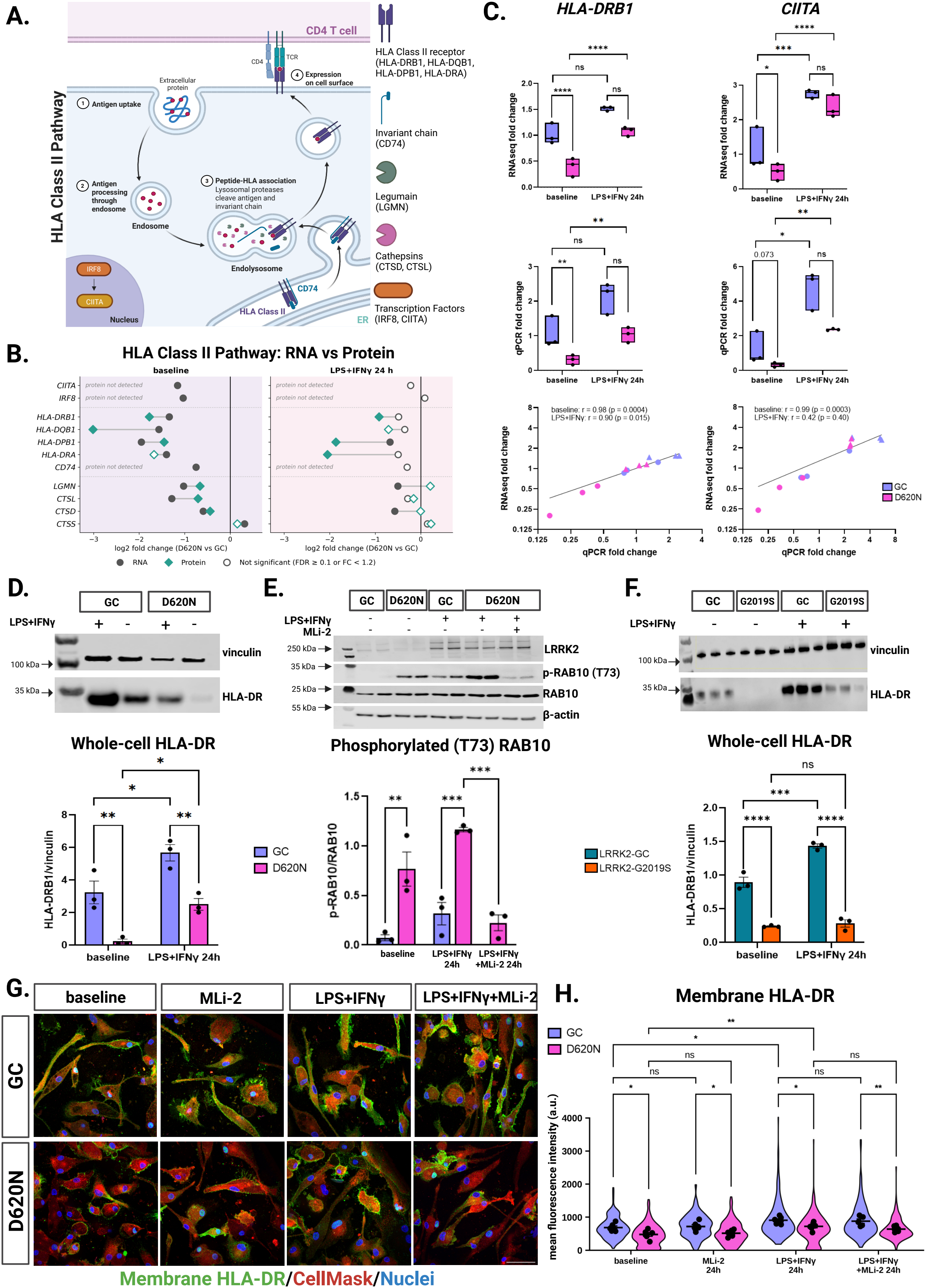
VPS35 D620N reduces HLA class II expression, which is not rescued by LRRK2 kinase inhibition. **(A)** Schematic overview of the HLA class II antigen presentation pathway. **(B)** Log2 fold changes (D620N vs GC) of HLA class II pathway components at the RNA (grey circles) and protein (green diamonds) level under basal conditions and after 24 h of LPS+IFNγ. Filled symbols, FDR < 0.1 and fold change > 1.2; open symbols, not significant. **(C)** *HLA-DRB1* and *CIITA* expression measured by RNA-seq (top) and qPCR (middle; fold change relative to GC at baseline), and correlation between RNA-seq and qPCR fold changes (bottom; Pearson’s r). **(D)** Western blot and quantification of HLA-DR in GC and D620N iMGL, normalised to vinculin. **(E)** Western blot and quantification of RAB10 phosphorylation at Thr73, normalised to total RAB10, with or without the LRRK2 kinase inhibitor MLi-2 (100 nM, 24 h); LRRK2 and β-actin are shown. **(F)** Western blot and quantification of HLA-DR in LRRK2 G2019S iMGL and their isogenic gene-corrected control, normalised to vinculin. **(G)** Representative images of non-permeabilised staining for surface HLA-DR (green), with CellMask plasma membrane stain (red) and Hoechst (blue), under the indicated conditions. Scale bar, 50 µm. **(H)** Quantification of surface HLA-DR as mean fluorescence intensity per cell; violins show individual cells and dots the means of individual wells. Bar graphs show mean ± SEM of n = 5-6 independent differentiations. Statistics: two-way ANOVA with Šídák’s **(C)** or Tukey’s **(D, F, H)** multiple comparisons test; one-way ANOVA with Šídák’s test for planned comparisons **(E)**; RNA-seq significance from DESeq2 (**C**, top). For **(C-F)** n = 3; for **(H)** n = 5-6. *P < 0.05, **P < 0.01, ***P < 0.001, ****P < 0.0001; ns, not significant.

Despite the smaller transcriptional differences following stimulation, HLA-DR protein abundance remained significantly reduced in D620N iMGL, both at baseline (P = 0.0087) and after LPS+IFNγ (P = 0.0063), as determined by Western blotting (**Fig. 3D**). To assess whether this reduction depends on LRRK2 kinase activity, we first examined phosphorylation of the LRRK2 substrate RAB10 at Thr73, a well-established readout of LRRK2 activation by VPS35 D620N (15,32). Consistent with these studies, p-RAB10 was increased in D620N iMGL at baseline (P = 0.0031) and after stimulation (P = 0.0007) and was reduced by 24 h of treatment with 100 nM of the LRRK2 kinase inhibitor MLi-2 (P = 0.0003) (**Fig. 3E**). Inflammatory stimulation itself engaged the LRRK2 pathway: *LRRK2* transcripts were strongly increased by LPS+IFNγ in both genotypes (approximately 9-fold; FDR < 0.001), as were transcripts of its substrates *RAB10*, *RAB8A* and *RAB29*, and a corresponding increase in LRRK2 protein was observed by Western blot (**Table S5;** **Fig. 3E**), consistent with the known induction of LRRK2 by IFN-γ in myeloid cells (33,34). Importantly, neither *LRRK2* transcripts nor LRRK2 protein differed between genotypes, indicating that the increased RAB10 phosphorylation in D620N iMGL reflects enhanced kinase activity rather than higher LRRK2 abundance.

We then quantified cell-surface HLA-DR by non-permeabilised immunostaining (**Fig. 3G, H**). Surface HLA-DR was lower in D620N than in GC iMGL under all conditions (two-way ANOVA, genotype P = 0.0004). LPS+IFNγ increased surface HLA-DR in both genotypes to a similar extent (+33% in GC and +46% in D620N; interaction P = 0.96), but D620N iMGL remained below GC iMGL. MLi-2 did not restore surface HLA-DR in D620N iMGL, either at baseline or after stimulation (**Fig. 3H**). Reduced HLA class II expression was reproduced in iMGL from a second, independent VPS35 D620N patient, compared with its own isogenic gene-corrected control, with a reduction of similar magnitude: *HLA-DRB1* transcripts were reduced to approximately 0.3-fold of control at baseline, and HLA-DR protein by approximately 70%, which was not rescued by MLi-2 (**Fig. S4A, B**).

At the transcriptome level, MLi-2 had a broad effect on stimulated D620N iMGL (3,866 differentially expressed genes), but did not restore a GC-like profile: D620N iMGL treated with LPS+IFNγ and MLi-2 clustered closely with D620N iMGL treated with LPS+IFNγ alone by principal component analysis (**Fig. S5B**), and of the 3,038 genes that differed between D620N and GC iMGL after stimulation, 57% remained different after MLi-2 treatment, whereas 41% were no longer different from stimulated GC iMGL (**Fig. S5C**). Although part of the innate immune response was attenuated by MLi-2, persisting differences were enriched for antigen processing and presentation, including *HLA-DPA1*, *HLA-DPB1*, *HLA-DMB*, *CTSD* and *LGMN* (FDR = 0.0027; **Fig. S5D-E**), further supporting that LRRK2 kinase inhibition does not restore the HLA class II machinery.

To investigate whether reduced HLA class II expression extends beyond VPS35-associated PD, we examined patient-derived iMGL carrying the LRRK2 G2019S mutation. Western blot analysis revealed significantly reduced HLA-DR abundance in G2019S iMGL compared with their isogenic gene-corrected control, both at baseline and following LPS+IFNγ stimulation (both P < 0.0001; **Fig. 3F**), consistent with a recent report of reduced HLA class II expression in peripheral monocytes from LRRK2 G2019S PD patients, which was likewise not restored by LRRK2 kinase inhibition with 100 nM MLi-2 for 18 h (35).

Together, these findings indicate that VPS35 D620N is associated with reduced HLA class II expression at the transcriptional, total protein, and cell-surface levels. This phenotype persists following inflammatory stimulation, is not rescued by LRRK2 kinase inhibition, and is also observed in LRRK2 G2019S iMGL.

### VPS35 D620N alters the transcriptional and functional response of iMGL to inflammatory stimulation

Having identified alterations in microglial function and antigen presentation machinery, we next investigated whether VPS35 D620N also modifies the transcriptional response of iMGL to inflammatory stimulation, rather than only shifting gene expression levels between genotypes. To this end, we tested for a genotype × stimulation interaction in the RNA-seq data and found a total of 622 genes with a significant interaction (FDR < 0.1 and fold change > 1.2), indicating that their response to stimulation differed between D620N and GC iMGL (**Fig. 4A**). Because a significant interaction can reflect either the convergence of pre-existing genotype differences or the emergence of new differences following stimulation, we classified these genes according to their differential expression at baseline, after stimulation, or under both conditions (**Fig. 4A**). Nearly half (290 genes) differed between genotypes only at baseline, with their expression converging following stimulation. In contrast, 181 genes differed only after stimulation, identifying genotype-associated differences that emerged specifically under inflammatory conditions. Of these, 78 reached higher and 103 lower expression in stimulated D620N than in GC iMGL. A further 114 genes differed in both conditions, and 37 showed small, opposite genotype differences in the two conditions that reached significance only in the interaction analysis (**Fig. 4A**).

**Figure 4.**
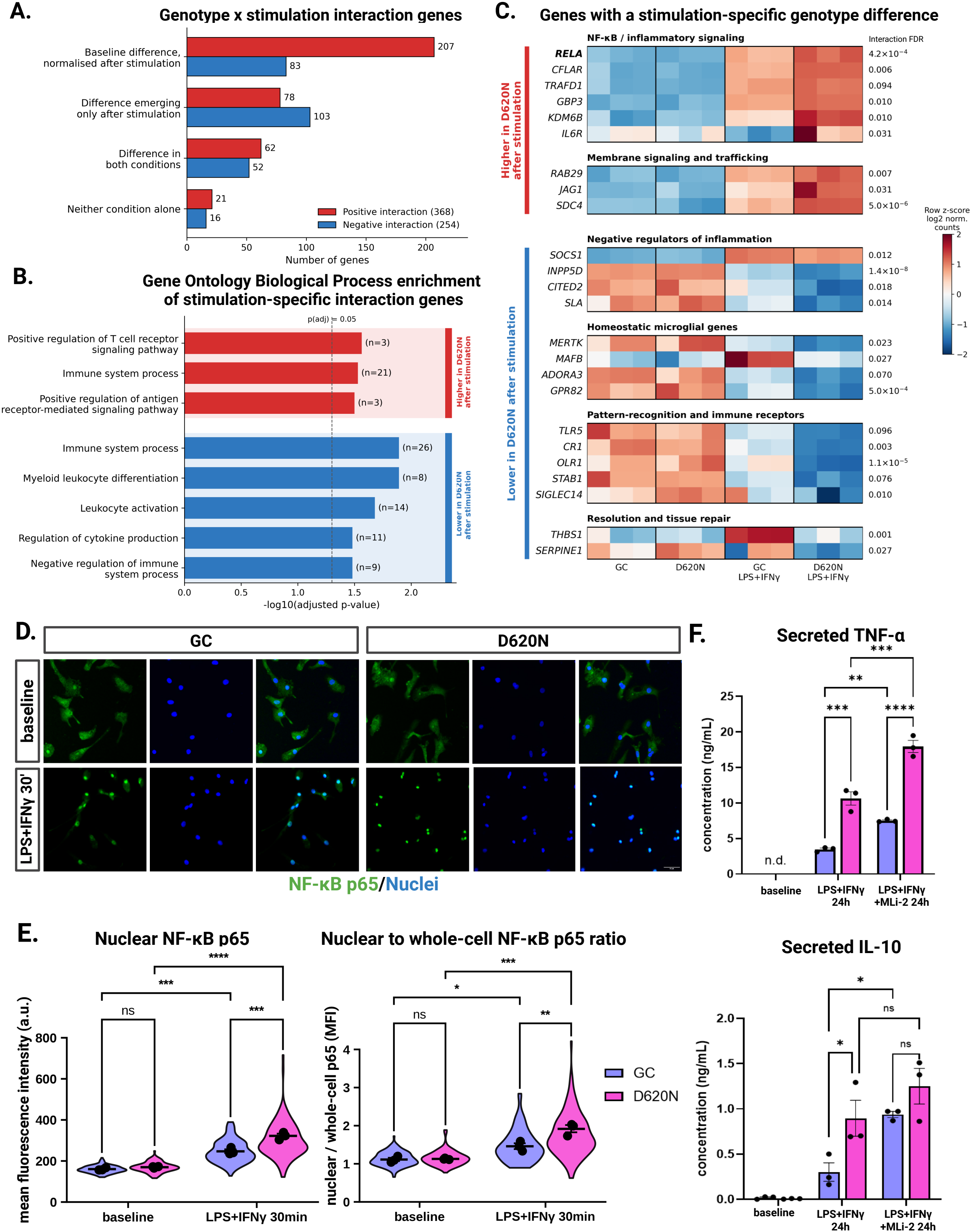
VPS35 D620N alters the response of iMGL to inflammatory stimulation. **(A)** Classification of the 622 genes with a significant genotype × stimulation interaction (DESeq2; FDR < 0.1, fold change > 1.2) according to whether D620N and GC iMGL differed at baseline only, after LPS+IFNγ only, in both conditions, or in neither condition. Red, positive interaction (relatively higher expression in D620N after stimulation); blue, negative interaction. **(B)** Gene Ontology Biological Process terms enriched among interaction genes that differed between genotypes only after stimulation, higher (red) or lower (blue) in D620N iMGL (g:Profiler; background, all expressed genes; Benjamini–Hochberg-adjusted). The dashed line indicates adjusted P = 0.05. **(C)** Selected genes with a stimulation-specific genotype difference, grouped by function. Row z-scores of log2-normalised counts; right, interaction FDR. **(D)** Representative images of NF-κB p65 (green) and nuclei (blue) in GC and D620N iMGL under basal conditions and 30 min after LPS+IFNγ. Scale bar, 50 µm **(E)** Quantification of nuclear p65 intensity and the ratio of nuclear to whole-cell p65 intensity. Violins show individual cells and dots show the means of n = 3 independent differentiations. **(F)** TNF-α and IL-10 in conditioned medium after 24 h of LPS+IFNγ, with or without MLi-2 (100 nM), measured by Lumit immunoassay. n.d., not detected (below the detection limit). Bar graphs show mean ± SEM of n = 3 differentiations. Statistics for **(E)** and **(F)**: Analyses were performed on differentiation means by two-way ANOVA with Tukey’s multiple comparisons test; for TNF-α, baseline values were below the detection limit and only stimulated conditions were analyzed. *P < 0.05, **P < 0.01, ***P < 0.001, ****P < 0.0001; ns, not significant.

Functional enrichment analysis of the genes with lower expression in stimulated D620N iMGL highlighted immune system processes (FDR = 0.013), myeloid leukocyte differentiation (FDR = 0.013), leukocyte activation (FDR = 0.021), regulation of cytokine production (FDR = 0.033) and negative regulation of immune system process (FDR = 0.033), whereas genes with higher expression showed more modest enrichment for immune system process (FDR = 0.030) and T cell receptor signaling (FDR = 0.027) (**Fig. 4B**). At the gene level (**Fig. 4C**), stimulated D620N iMGL exhibited higher expression of *RELA,* encoding the NF-κB p65 subunit, alongside several genes involved in inflammatory signaling, including *CFLAR*, *TRAFD1*, *GBP3*, *KDM6B,* and *IL6R*. In contrast, several negative regulators of inflammatory signaling (*SOCS1*, *INPP5D*, *CITED2*, *SLA*), homeostatic and inflammation-resolving microglial genes (*MERTK*, *MAFB*, *ADORA3*, *GPR82*), and pattern-recognition or phagocytic receptors (*TLR5*, *CR1*, *OLR1*, *STAB1*, *SIGLEC14*) were expressed at lower levels in D620N iMGL. Genes associated with tissue remodeling and repair, including *THBS1* and *SERPINE1*, were also reduced. Stimulation-specific differences additionally involved genes associated with lipid metabolism, which are examined in the following section alongside the lipidomic data. Together, these findings suggest that D620N iMGL exhibit an altered inflammatory transcriptional response, characterized by increased expression of selected inflammatory mediators alongside reduced expression of genes involved in immune regulation and microglial homeostasis.

Given the increased expression of *RELA* and the altered regulation of inflammatory signaling genes, we next examined whether these transcriptional changes were accompanied by enhanced NF-κB activation. To this end, nuclear translocation of the NF-κB subunit p65 was assessed 30 min after LPS+IFNγ stimulation (**Fig. 4D, E**). Nuclear p65 did not differ between genotypes at baseline but increased more strongly in D620N than in GC iMGL after stimulation (genotype × stimulation interaction, P = 0.002); the nuclear-to-whole-cell p65 ratio showed the same pattern (interaction P = 0.009), indicating enhanced early NF-κB activation in D620N iMGL.

Notably, D620N iMGL secreted about three times more of the pro-inflammatory cytokine TNF-α than GC iMGL after 24 h of LPS+IFNγ (10.6 vs 3.5 ng/ml; P = 0.0002), as well as more of the anti-inflammatory cytokine IL-10 (0.90 vs 0.30 ng/ml; P = 0.044) (**Fig. 4F**). In myeloid cells, IL-10 is induced together with pro-inflammatory cytokines downstream of pattern recognition receptors, through NF-κB and MAP kinase signaling (36,37), so this combination is consistent with an overall amplified response downstream of the enhanced NF-κB activation, rather than a shift towards a pro- or anti-inflammatory state. A similar combination of elevated pro- and anti-inflammatory cytokines, including TNF and IL-10, has been reported in the blood of PD patients (38). Of note, increased IL-10 secretion was also observed in iMGL from the second D620N patient, which secreted about twice as much IL-10 as their isogenic control after LPS+IFNγ (**Fig. S4C**).

LRRK2 kinase inhibition with MLi-2 did not reduce cytokine release. Instead, MLi-2 increased TNF-α secretion in both genotypes (GC, 3.5 to 7.5 ng/ml, P = 0.009; D620N, 10.6 to 18.0 ng/ml, P = 0.0002), so that TNF-α remained higher in D620N than in GC iMGL (P < 0.0001). MLi-2 also increased IL-10 secretion in GC iMGL (P = 0.029), abolishing the genotype difference in IL-10 (**Fig. 4F**). These increases were not due to cytotoxicity, as MLi-2 did not increase LDH release **(Fig. S5A).** Taken together, these data indicate that LRRK2 kinase inhibition did not reverse the enhanced cytokine secretion of D620N iMGL, although it attenuated part of the innate immune transcriptional response (**Fig. S5D**), suggesting that the inflammatory phenotype is at least partly independent of LRRK2 kinase activity.

Together, these results show that VPS35 D620N alters the transcriptional and functional response of iMGL to inflammatory stimulation, with loss of homeostatic and regulatory gene expression, enhanced NF-κB activation and increased TNF-α and IL-10 secretion. As this increased cytokine secretion persisted despite LRRK2 kinase inhibition, it does not appear to depend on ongoing LRRK2 kinase activity.

### VPS35 D620N iMGL accumulate sphingolipids and lipid droplets upon inflammatory stimulation

Inflammatory activation reprograms lipid metabolism in microglia, and microglia that accumulate lipid droplets adopt a dysfunctional, pro-inflammatory state with impaired phagocytosis (17). Given our findings regarding decreased phagocytic capacity and enhanced inflammatory response in D620N iMGL, we examined the lipidome of GC and D620N iMGL in more detail. At baseline, only 8 lipid species differed between genotypes (5 higher and 3 lower in D620N iMGL; FDR < 0.1 and fold change > 1.2) (**Fig. 5A**). After stimulation, in contrast, 116 unique lipid species differed between genotypes, almost all of which were higher in D620N iMGL (111 up, 5 down) (**Fig. 5A**). Stimulation itself altered only five lipid species within each genotype, indicating that the genotype difference emerged specifically in the stimulated state rather than reflecting a large effect of stimulation in either genotype alone.

**Figure 5.**
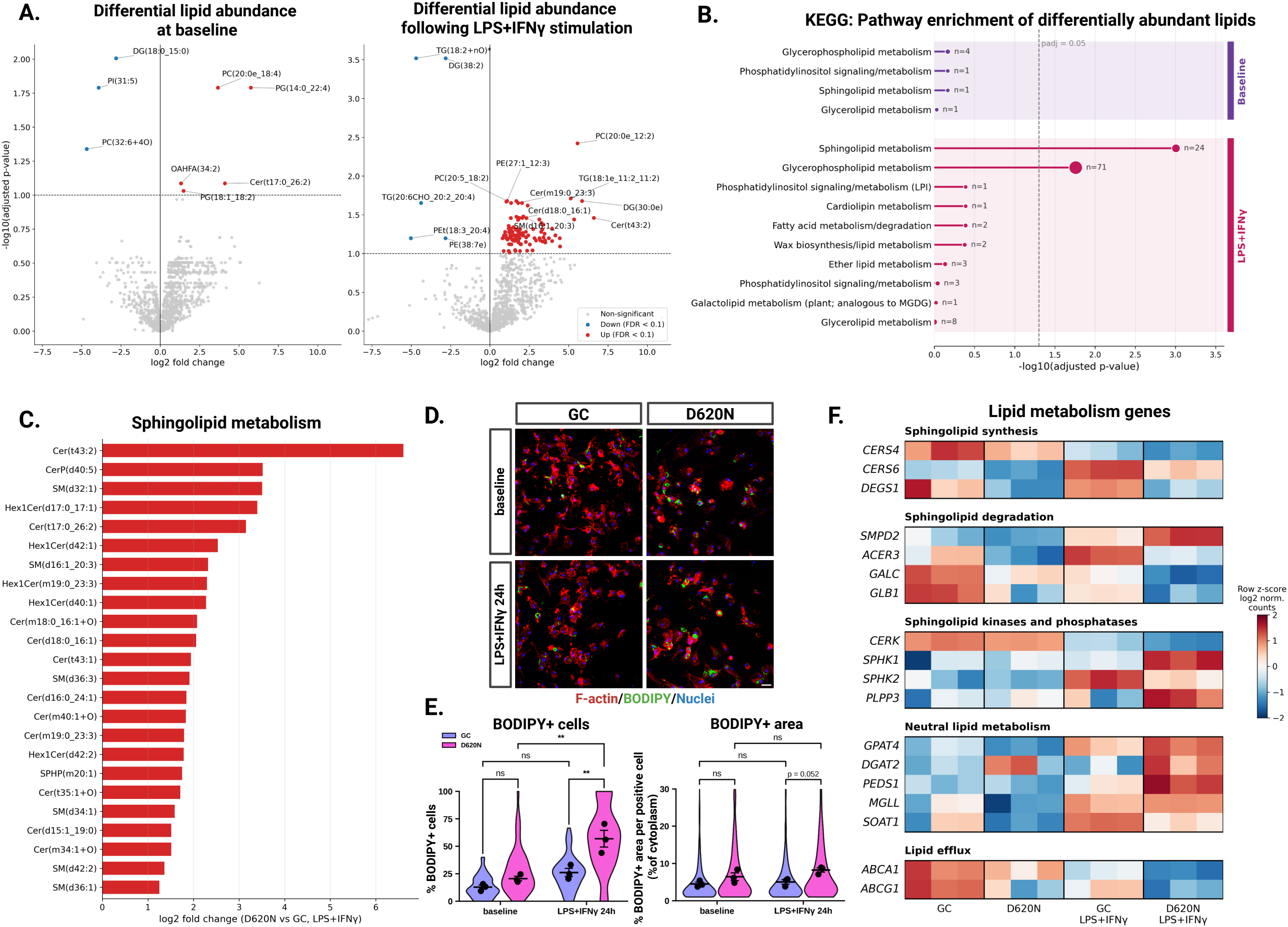
VPS35 D620N iMGL accumulate sphingolipids and neutral lipids upon inflammatory stimulation. **(A)** Volcano plots of lipid species in D620N vs GC iMGL under basal conditions (left) and after 24 h of LPS+IFNγ (right), measured by untargeted lipidomics (positive and negative ion modes combined; n = 3 differentiations). Red and blue, lipids higher or lower in D620N iMGL respectively (limma; FDR < 0.1, fold change > 1.2); dashed line, FDR = 0.1. **(B)** KEGG pathways over-represented among differentially abundant lipids (one-sided Fisher’s exact test against all detected lipid species mapped to KEGG pathways, n = 1,078; Benjamini–Hochberg-adjusted). n, number of differentially abundant lipid species per pathway; dashed line, adjusted P = 0.05. **(C)** Log2 fold changes (D620N vs GC, after LPS+IFNγ) of the 24 differentially abundant sphingolipid species. **(D)** Representative images of neutral lipids stained with BODIPY 493/503 (green), F-actin (phalloidin, red) and nuclei (blue). Scale bar, 50 µm. **(E)** Percentage of BODIPY+ cells (cells with ≥ 1% of the cytoplasm above threshold) and BODIPY+ area per positive cell (% of cytoplasm). Violins show individual cells and dots the means of n = 3 differentiations; bars show mean ± SEM. Statistics were performed on differentiation means by two-way ANOVA with Tukey’s multiple comparisons test. In the area panel, the y-axis is truncated at 30%; 34 of 1,644 cells with higher values are included in all analyses. *P < 0.05, **P < 0.01; ns, not significant. **(F)** Lipid metabolism genes that differed between genotypes after LPS+IFNγ (FDR < 0.1, fold change > 1.2) or showed a significant genotype × stimulation interaction (RNA-seq). Row z-scores of log2-normalized counts.

Pathway analysis showed no enrichment among the lipids that differed at baseline. After stimulation, the differentially abundant lipids were most strongly enriched for sphingolipid metabolism (2.1-fold; FDR = 0.001) and, to a lesser extent, glycerophospholipid metabolism (1.25-fold; FDR = 0.018) (**Fig. 5B**). All 24 differentially abundant sphingolipids, mainly ceramides, hexosylceramides and sphingomyelins, were higher in D620N iMGL (**Fig. 5C**), as were 70 of the 71 glycerophospholipids assigned to glycerophospholipid metabolism, most of them phosphatidylcholines and phosphatidylethanolamines (**Table S3**).

To further characterize lipid homeostasis in D620N iMGL, we assessed intracellular neutral lipid accumulation by staining lipid droplets with BODIPY 493/503 (**Fig. 5D, E**). At baseline, the proportion of BODIPY+ cells did not differ significantly between genotypes. After LPS+IFNγ, the proportion of BODIPY+ cells increased in D620N iMGL (from 21% to 57%; P < 0.01) but not significantly in GC iMGL (from 13% to 26%), so that stimulated D620N iMGL contained more than twice as many BODIPY+ cells as GC iMGL (P = 0.0055; genotype × stimulation interaction, P = 0.033) (**Fig. 5E**). Among BODIPY+ cells, the BODIPY+ area per cell was higher in D620N than in GC iMGL across conditions (genotype effect, P = 0.007; 8.3% vs 5.0% of the cytoplasm after LPS+IFNγ, P = 0.052) and was not significantly altered by stimulation (P = 0.14) (**Fig. 5E**). Thus, inflammatory stimulation increased the number of lipid droplet-containing cells in D620N iMGL, and lipid droplet-containing D620N cells carried more neutral lipid than GC cells. Since loss of VPS35 has been reported to promote lipid droplet formation in microglial cells (17), we also examined VPS35 levels. VPS35 did not differ between genotypes but was reduced by LPS+IFNγ in both GC and D620N iMGL, at the transcript and protein level, whereas the other retromer subunits changed in different directions (**Fig. S6B–E**).

To relate the sphingolipid and neutral lipid changes to gene expression, we examined lipid metabolism genes that differed between genotypes after stimulation or showed a significant genotype × stimulation interaction (**Fig. 5F**). Surprisingly, genes required for *de novo* ceramide synthesis (*CERS4*, *CERS6*, *DEGS1*) were lower in D620N iMGL, indicating that the accumulation of ceramides was unlikely to result from increased synthesis. Instead, D620N iMGL showed changes that would reduce ceramide turnover: the ceramidase *ACER3*, which degrades ceramide, and ceramide kinase (*CERK*), which converts it into ceramide-1-phosphate, were lower, whereas the sphingomyelinase *SMPD2*, which generates ceramide from sphingomyelin, and the phosphatase *PLPP3*, which converts ceramide-1-phosphate back into ceramide, were higher after stimulation. D620N iMGL also expressed lower levels of the lysosomal enzymes that degrade hexosylceramides (*GALC*, *GLB1*). Several of these sphingolipid metabolism genes, including *CERS6*, *DEGS1* and *GALC*, were already lower in unstimulated cells, suggesting a pre-existing alteration that becomes apparent at the lipid level only upon stimulation. More broadly, lysosomal hydrolases such as CTSD, CTSL and LGMN were reduced at both the RNA and protein level, and the lysosomal membrane protein LAMP1 was lower at baseline and after stimulation (**Fig. S6A, F–G**), consistent with a reduced lysosomal degradative capacity.

In parallel, stimulated D620N iMGL expressed higher levels of the triacylglycerol-synthesizing enzymes *GPAT4* and *DGAT2* and lower levels of the cholesterol efflux transporters *ABCA1* and *ABCG1*, consistent with increased neutral lipid storage. Together, these data show that, upon inflammatory stimulation, D620N iMGL accumulate sphingolipids and neutral lipids, accompanied by an expression profile indicative of reduced lipid degradation and efflux.

## Discussion

In this study, we provide, to our knowledge, the first characterization of the molecular and functional consequences of VPS35 D620N in human microglia-like cells (iMGL). Under basal conditions, D620N iMGL showed impaired phagocytosis, reduced expression of HLA class II and the antigen-processing machinery, and increased LRRK2 kinase activity. Inflammatory stimulation further revealed exaggerated morphological changes, enhanced NF-κB activation and cytokine secretion, reduced expression of homeostatic genes and negative regulators of inflammation, and accumulation of sphingolipids and lipid droplets. LRRK2 kinase inhibition reduced RAB10 phosphorylation but did not restore HLA-DR expression or cytokine secretion, and reduced HLA-DR was also present in iMGL carrying LRRK2 G2019S.

Rather than affecting isolated functions, VPS35 D620N appears to induce a broader state of microglial dysfunction. The combination of impaired phagocytosis, reduced MHC class II expression, exaggerated inflammatory responses and lipid droplet accumulation resembles lipid droplet-accumulating microglia (LDAM), which emerge during ageing and after inflammatory challenge in mice (17). Notably, loss of VPS35 was among the genetic perturbations identified in that study as promoting lipid droplet formation in microglial cells, linking retromer function to this state.

Our findings are also consistent with a recent study of VPS35 D620N knock-in mice, in which microglia showed signs of chronic activation, an exaggerated response to peripheral LPS and impaired lipid handling (39). Microglia from these mice did, however, show increased CD68 content and synaptic engulfment *in vivo*, in contrast to the reduced zymosan phagocytosis and reduced expression of complement C1q components, which tag synapses for elimination, in D620N iMGL. These differences may reflect the different phagocytic substrates examined, species, cellular environment and mutation zygosity, but both models indicate that VPS35 D620N alters microglial responses to inflammatory challenge.

Several of our findings are consistent with a partial loss of retromer function. Knockdown of VPS35 in microglia promotes lipid droplet accumulation, reduces lysosomal protein levels and impairs phagocytosis, whereas overexpression of wild-type VPS35 attenuates lipid accumulation and inflammatory responses, and D620N disrupts the interaction of VPS35 with RAB7 (16,18). Mechanistically, retromer retrieves cargo from endosomes to the *trans*-Golgi network and plasma membrane, including the cation-independent mannose-6-phosphate receptor (CI-M6PR), which delivers newly synthesised hydrolases to lysosomes, and VPS35 D620N impairs CI-M6PR retrieval and the sorting of lysosomal enzymes such as cathepsin D (13,40). Consistent with this, D620N iMGL showed lower levels of lysosomal proteases (CTSD, CTSL, CTSZ, LGMN) at the RNA and protein level, lower expression of sphingolipid-degrading enzymes (*GALC*, *GLB1*, *ACER3*) and lower LAMP1 (**Fig. S6A, F, G**), without increased expression of genes for *de novo* ceramide synthesis. Reduced lysosomal degradation may therefore contribute to the accumulation of ceramides and hexosylceramides after stimulation. Reduced lysosomal degradation could also limit antigen processing for MHC class II presentation. The reduction of HLA class II itself arose at least in part at the transcriptional level, through lower *CIITA*, but impaired trafficking may also contribute: in dendritic cells, retromer and the WASH complex, whose interaction with VPS35 is weakened by D620N, are required to recycle MHC class II and retain it at the cell surface (41). Whole-cell and surface HLA-DR were reduced to a similar extent in D620N iMGL, arguing against a selective block in delivery to the plasma membrane, but impaired recycling would be expected to reduce both pools, as unretained MHC class II is internalized and degraded.

Several D620N-related phenotypes emerged or became more pronounced after stimulation. We also found that LPS+IFNγ reduced VPS35 transcript and protein levels in both genotypes (**Fig. S6B–E**), consistent with reduced microglial VPS35 reported in PD models (18), although the other retromer subunits were not reduced in parallel, so the consequences for complex assembly remain to be determined. Combining these observations, we propose a two-hit model in which VPS35 D620N impairs retromer function under basal conditions, while inflammation reduces VPS35 levels and may increase demand on the endolysosomal system, so that in D620N iMGL retromer capacity becomes insufficient to maintain endolysosomal homeostasis. In support of this, mice with approximately 50% reduced VPS35 protein levels show increased neuroinflammation after peripheral LPS (39). This model remains to be tested directly: VPS35 overexpression or pharmacological retromer stabilization (for example with R55; Mecozzi et al. 2014) in stimulated D620N iMGL, and VPS35 knockdown in GC iMGL, would establish whether reduced retromer capacity underlies the lipid and endolysosomal phenotypes.

VPS35 D620N has a strong effect on LRRK2 kinase activity (15), and RAB10 phosphorylation was accordingly increased in D620N iMGL. However, MLi-2 normalised RAB10 phosphorylation without restoring HLA-DR expression or cytokine secretion, and most transcriptional differences between D620N and GC iMGL, including those related to antigen presentation, phagocytosis and endocytosis, persisted after treatment (**Fig. S5**). These findings parallel observations in D620N knock-in neurons, in which LRRK2 kinase inhibition reversed RAB10 phosphorylation but not synaptic abnormalities (32), and in human monocytes and macrophages, in which LRRK2 kinase inhibitors did not reduce stimulated cytokine release (43), and did not restore HLA-DR expression in cells from LRRK2 G2019S carriers (35). Together with the reduced HLA-DR in G2019S iMGL, these data suggest that altered MHC class II expression is a shared feature of cells carrying mutations in different genes that converge on the LRRK2–retromer pathway. As LRRK2 also regulates endosomal recycling through phosphorylation of RAB GTPases, a shared endolysosomal trafficking defect could underlie this phenotype in both genotypes, although the lack of rescue by MLi-2 suggests that it does not depend on ongoing LRRK2 kinase activity.

Nevertheless, LRRK2 kinase inhibition had an effect on the immune phenotype: a subset of inflammatory and interferon-stimulated genes that were elevated in stimulated D620N iMGL, including *CHI3L1*, *ACOD1*, *GSDMD* and *IFI6*, returned to levels comparable to stimulated GC iMGL after MLi-2 treatment (**Fig. S5E**). Other D620N phenotypes are clearly LRRK2-dependent, as MLi-2 rescues dopamine release deficits in D620N knock-in mice (44), and in iPSC-derived dopaminergic neurons from the same two patients studied here, impaired PINK1/parkin-mediated mitophagy was fully rescued by LRRK2 kinase inhibition (19). The contrast with our microglial data, obtained in the same genetic backgrounds, suggests that the contribution of LRRK2 kinase activity to D620N-associated dysfunction is cell-type dependent, and that VPS35 D620N acts through both a gain of LRRK2 kinase activity and a partial loss of retromer function, with the microglial phenotypes described here most consistent with the latter. As LRRK2 kinase inhibitors are in clinical development for PD, our results suggest that they may not correct all disease-relevant changes in microglia.

These findings may have several implications for PD. First, genetic variation in the HLA class II region is associated with sporadic PD (45), T cells from PD patients recognise α-synuclein-derived peptides presented by HLA class II (6), HLA-DR-positive microglia are abundant in the PD substantia nigra (3), and deletion of MHC class II protects against α-synuclein-induced neurodegeneration in mice (5). These studies have mostly been interpreted as evidence that increased antigen presentation drives disease. However, reduced MHC class II expression has also been reported in PD-associated microglia. A recent study identified significantly reduced expression of *HLA-DPA1*, *HLA-DPB1* and *HLA-DQA1* in LRRK2 G2019S iMGL compared with their isogenic control, as well as reduced *HLA-DRA* expression in a subpopulation of microglia from postmortem sporadic PD midbrain tissue (46). Together with our findings of reduced HLA class II expression in VPS35 D620N and LRRK2 G2019S iMGL, and previous observations of reduced HLA-DR expression in monocytes from G2019S carriers (35), these results suggest that MHC class II downregulation may occur across different genetic and sporadic forms of PD. Rather than uniformly increased antigen presentation, PD may therefore involve divergent alterations in microglial antigen-presentation machinery, potentially affecting how microglia shape T-cell responses to specific antigens, *i.e.* α-synuclein.

Second, sphingolipid metabolism is closely linked to PD. Variants in *GBA1*, which encodes the lysosomal enzyme that degrades glucosylceramide, are the most common genetic risk factor for PD, and glucosylceramide accumulation promotes α-synuclein aggregation (47); variants in *SMPD1*, encoding acid sphingomyelinase, are also associated with PD risk (48), and *GALC* has been identified as a PD risk locus (49). Altered sphingolipid metabolism has also been reported in sporadic PD patients, with increased circulating glycosphingolipids, including hexosylceramides, and region-specific accumulation of glycosphingolipids in postmortem PD brains (50). The accumulation of ceramides and hexosylceramides, together with reduced expression of lysosomal sphingolipid hydrolases including *GALC*, in D620N iMGL, suggests that VPS35-associated PD may converge with other genetic and sporadic forms of PD on disrupted lysosomal sphingolipid metabolism.

Third, several phenotypes emerged or became more pronounced following inflammatory stimulation, suggesting that inflammatory challenges may exacerbate pre-existing microglial dysfunction in VPS35 D620N mutation carriers. This is consistent with the concept of microglial priming, whereby ageing and neurodegeneration increase microglial sensitivity to subsequent inflammatory stimuli (51). Repeated inflammatory events over a lifetime could therefore contribute to the late onset and variable penetrance of VPS35-associated PD, although this remains speculative. Whether the combination of impaired phagocytosis, altered lipid handling and exaggerated inflammatory responses contributes to neuronal dysfunction or degeneration requires further investigation in microglia–neuron co-culture and *in vivo* models.

Nonetheless, some aspects of our study warrant consideration when interpreting these findings. iMGL cultured alone lack interactions with other brain cells and resemble young rather than aged microglia, and LPS+IFNγ does not reproduce the complexity of PD-associated neuroinflammation; responses to disease-relevant stimuli such as α-synuclein aggregates remain to be tested. Additionally, functional assays of antigen presentation and T-cell activation are needed to establish the consequences of reduced MHC class II expression.

Despite these limitations, our study has several strengths. The use of an isogenic gene-corrected control minimizes the influence of genetic background, and by examining the same model at multiple levels, from morphology and phagocytosis to cytokine secretion, transcriptome, proteome and lipidome, we followed recommendations to integrate molecular signatures with functional assessments (52). This approach identified phenotypes supported by several independent readouts, most notably reduced HLA class II at the transcript, total protein and cell-surface level. Importantly, reduced HLA-DR expression was also confirmed in a second independent VPS35 D620N patient-derived iMGL model, supporting the reproducibility of this phenotype across distinct genetic backgrounds. Finally, comparing basal and stimulated conditions, with a formal genotype × stimulation analysis, distinguished abnormalities present in resting cells from altered responses to inflammation and revealed phenotypes that would have been missed under basal conditions alone.

### Conclusions

The PD-associated VPS35 D620N mutation alters multiple aspects of human iPSC-derived microglial function, combining impaired phagocytosis and reduced MHC class II expression under basal conditions with exaggerated inflammatory responses and accumulation of sphingolipids and lipid droplets following inflammatory stimulation. These findings are consistent with a combination of loss- and gain-of-function effects involving distinct molecular pathways, potentially including reduced retromer function and enhanced LRRK2 kinase activity. However, the lack of rescue of the tested immune phenotypes following LRRK2 kinase inhibition suggests that increased LRRK2 activity alone cannot account for the observed dysfunction. Together, our findings identify microglial dysfunction as a potential contributor to VPS35-associated PD and highlight the restoration of retromer function as a promising direction for future mechanistic and therapeutic investigations.

## Declarations

### Ethics approval and consent to participate

The human induced pluripotent stem cell lines used in this study were generated from samples obtained with informed consent from the donors, in accordance with the Declaration of Helsinki and applicable institutional ethical guidelines. The lines were derived under the ethical approvals described in the original publications, and their use in this study was approved by the Comité National d’Éthique de Recherche (CNER), Luxembourg, reference 201411/05: “Disease modeling of Parkinson’s disease using patient-derived fibroblasts and induced pluripotent stem cells” (DiMo-PD).

### Consent for publication

Not applicable.

### Availability of data and materials

Differentially expressed genes and differentially abundant proteins and lipids are provided in the supplementary material (Tables S3–S5). The processed transcriptomic, proteomic and lipidomic datasets generated in this study are available at Zenodo, doi.org/10.5281/zenodo.24661725, under embargo until publication of this article. Raw sequencing reads are not publicly available, as they contain genetic information from a patient donor; they are available from the corresponding author upon reasonable request. The LRRK2 G2019S iPSC lines are available from EBiSC. Additional datasets and iPSC lines are available from the corresponding author upon reasonable request, subject to ethical, data protection and institutional requirements.

### Authors’ contributions

**IB**: Conceptualization, Methodology, Validation, Formal analysis, Investigation, Data curation, Visualization, Funding acquisition, Writing – original draft, Writing – review and editing. **SLB**: Data curation, Formal analysis, Writing – review and editing. **NC**: Investigation, Data curation, Writing – review and editing. **MT**: Investigation, Writing – review and editing. **AT**: Formal analysis, Writing– review and editing. **AG**: Resources, Writing – review and editing. **GDM**: Resources, Writing – review and editing. **EG**: Resources, Writing – review and editing. **WV**: Resources, Writing – review and editing. **VG**: Conceptualization, Supervision, Methodology, Investigation, Funding acquisition, Writing – review and editing. **RK**: Conceptualization, Supervision, Funding acquisition, Writing – review & editing.

## Acknowledgements

We sincerely thank all donors who contributed biological samples to this study. We would also like to thank Dr. Elizabet Petkovski (Laboratoire national de santé, Luxembourg) for performing the STR tests of our iPSC lines, Dr. Sara Beatriz Gomes Fernandes (Luxembourg Centre for Systems Biomedicine) for administrative support throughout the study, Jessica Klaus for her assistance in organizing the RNA isolation and sequencing, and Dr. Ahmed Hemedan for his help with bioinformatics analysis.

## AI declaration

Claude (Anthropic) was used to assist with data visualization (generation of SuperPlots and heatmaps in Python) and with implementing the lipid class-to-KEGG pathway mapping and over-representation analysis. All analyses were designed, checked and interpreted by the authors, who take full responsibility for the content of this manuscript.

---

**Figure S1. Gene Ontology analysis of differentially expressed genes in VPS35 D620N iMGL.**

**(A, B)** Selected Gene Ontology Biological Process **(A)** and Cellular Component **(B)** terms enriched among genes differentially expressed between D620N and GC iMGL under basal conditions (purple) and after 24 h of LPS+IFNγ (magenta) (DESeq2; FDR < 0.1, fold change > 1.2; n = 3 differentiations). Enrichment was performed with g:Profiler against all expressed genes as background (17,309 genes), with Benjamini–Hochberg correction; up- and down-regulated genes were analysed together. Cellular Component terms were restricted to non-redundant terms containing ≤ 1,500 genes. n, number of differentially expressed genes annotated to each term; dashed line, adjusted P = 0.05.

**(C)** Heatmaps of genes annotated to the Gene Ontology terms “actin cytoskeleton organization” (left) and “phagocytosis” (right) that were differentially expressed between D620N and GC iMGL in at least one condition (DESeq2; FDR < 0.1, fold change > 1.2), plus the zymosan receptors *MRC1* and *CLEC7A*. Genes are grouped by function; values are row z-scores of log2 normalised counts across all samples (n = 3 differentiations per group).

**Figure S2. Gene Ontology analysis of differentially abundant proteins in VPS35 D620N iMGL.**

**(A, B)** Selected Gene Ontology Biological Process **(A)** and Cellular Component **(B)** terms enriched among proteins differentially abundant between D620N and GC iMGL under basal conditions (purple) and after 24 h of LPS+IFNγ (magenta) (limma; FDR < 0.1, fold change > 1.2; n = 3 differentiations). Enrichment was performed with g:Profiler against all quantified proteins as background (1,926 proteins), with Benjamini–Hochberg correction. Cellular Component terms were restricted to non-redundant terms containing ≤ 1,500 genes. n, number of differentially abundant proteins annotated to each term; dashed line, adjusted P = 0.05.

**(C)** Heatmaps of differentially abundant proteins annotated to the terms “translation”, “cellular respiration” and “response to stress” (the latter limited to the 30 proteins with the largest fold changes). Values are row z-scores of log2-normalised intensities across all samples. Grey: protein not detected in that sample.

**Figure S3. HLA class I pathway components are not reduced in VPS35 D620N iMGL.**

**(A)** Schematic overview of the HLA class I antigen presentation pathway.

**(B)** Log2 fold changes (D620N vs GC) of HLA class I pathway components at the RNA (grey circles) and protein (green diamonds) level under basal conditions and after 24 h of LPS+IFNγ. Filled symbols, FDR < 0.1 and fold change > 1.2; open symbols, not significant. NLRC5 protein was not detected.

**(C)** Expression of HLA class I pathway genes measured by RNA-seq (log2 normalised counts). Boxes show the median and range of n = 3 independent differentiations, with individual differentiations as dots. *FDR < 0.1, **FDR < 0.01, ***FDR < 0.001 (DESeq2, fold change > 1.2); ns, not significant.

**Figure S4. Reduced HLA class II expression and increased IL-10 secretion in iMGL from a second VPS35 D620N patient.**

**(A)** *HLA-DRB1* expression measured by qPCR under basal conditions and after 24 h of LPS+IFNγ, shown as fold change relative to the control at baseline for iMGL derived from a second VPS35 D620N patient (magenta) and their isogenic gene-corrected control (grey).

**(B)** Western blot and quantification of HLA-DR, normalised to β-actin, under basal conditions and after LPS+IFNγ with or without MLi-2 (100 nM, 24 h; D620N only). Data are from n = 2 independent differentiations and are shown without statistical testing.

**(C)** IL-10 in conditioned medium after 24 h of LPS+IFNγ, measured by Lumit immunoassay.

Statistics: Bar graphs show mean ± SEM; dots represent independent differentiations (n = 3 in **A** and **C**). In **(A):** two-way ANOVA with Šídák’s test for planned comparisons and **(C)**: two-way ANOVA with Tukey’s multiple comparisons test. *P < 0.05, **P < 0.01, ***P < 0.001; ns, not significant. *P < 0.05, **P < 0.01, ***P < 0.001; ns, not significant.

**Figure S5. Effect of LRRK2 kinase inhibition on the transcriptome of stimulated D620N iMGL.**

**(A)** LDH release was measured in culture supernatants from GC and VPS35 D620N iMGL following 24 h of treatment with MLi-2 (100 nM), LPS+IFNγ, or their combination. Cytotoxicity was expressed as a percentage relative to the positive control (lysed cells; 100% cytotoxicity). Data are presented as mean ± SEM from n = 3 independent differentiations. Two-way ANOVA with Tukey’s multiple comparison test; ns, not significant.

**(B)** Principal component analysis of all RNA-seq samples, including D620N iMGL treated with LPS+IFNγ and the LRRK2 kinase inhibitor MLi-2 (100 nM, 24 h).

**(C)** Genes differentially expressed between D620N and GC iMGL after LPS+IFNγ (DESeq2; FDR < 0.1, fold change > 1.2), classified by their status after MLi-2 treatment of D620N iMGL: persisting (still different from GC iMGL in the same direction), reverted (no longer different from GC iMGL), or still different, but in the opposite direction.

**(D)** Gene Ontology Biological Process terms enriched among persisting and reverted genes, analysed separately for genes higher or lower in D620N iMGL (g:Profiler; background, all expressed genes; Benjamini–Hochberg-adjusted). n, number of genes annotated to each term; dashed line, adjusted P = 0.05. GC iMGL were not treated with MLi-2; all comparisons after MLi-2 are therefore with GC iMGL stimulated with LPS+IFNγ alone. n = 3 differentiations per group.

**(E)** Genes higher in stimulated D620N than GC iMGL and significantly reduced by MLi-2 (FDR < 0.1, fold change > 1.2), with a mean normalised count ≥ 100, selected from the enriched immune-related GO terms in **(C)** and grouped by function. Values are row z-scores of log2 normalised counts.

**Figure S6. Endolysosomal pathway, retromer expression, and LAMP1 in VPS35 D620N iMGL.**

**(A)** Log2 fold changes (D620N vs GC) of endolysosomal pathway components at the RNA (grey circles) and protein (green diamonds) level under basal conditions and after 24 h of LPS+IFNγ, grouped into lysosomal hydrolases, lysosomal membrane and transport proteins, V-ATPase subunits, and retromer and endosomal sorting components. Filled symbols, FDR < 0.1 and fold change > 1.2; open symbols, not significant; n.d., protein not detected.

**(B)** Expression of the retromer subunits *VPS35*, *VPS29*, *VPS26A* and *VPS26B* measured by RNA-seq (log2 normalised counts). Boxes show the median and range of n = 3 differentiations.

**(C)** *VPS35* expression measured by qPCR under basal conditions and after 3 h of LPS+IFNγ, shown as fold change relative to GC at baseline.

**(D)** Representative images of VPS35 immunostaining (green; nuclei, blue) under basal conditions and after 24 h of LPS+IFNγ. Scale bar, 50 μm.

**(E)** Quantification of relative VPS35 abundance as integrated fluorescence intensity per field divided by the number of nuclei; violins show individual fields and dots show the means of n = 3 independent differentiations. Bar graphs show mean ± SEM.

**(F)** Representative images of LAMP1 (red), with CFSE as a cytoplasmic marker (green) and nuclei (blue), under basal conditions and after 24 h of LPS+IFNγ. Scale bar, 50 μm.

**(G)** Quantification of relative LAMP1 abundance as integrated fluorescence intensity per field divided by the number of nuclei; violins show individual fields and dots show the means of n = 4 independent differentiations. Bar graphs show mean ± SEM.

Statistics: two-way ANOVA with Tukey’s multiple comparisons test on differentiation means (**C, E, G**). *P < 0.05, **P < 0.01, ***P < 0.001, ****P < 0.0001; ns, not significant; exact P values are shown where 0.05 ≤ P < 0.1.

## References

1. Dorsey ER, Sherer T, Okun MS, Bloem BR. The Emerging Evidence of the Parkinson Pandemic. J Park Dis. 2018;8(s1):S3–8. doi:10.3233/JPD-181474 PubMed PMID: 30584159; PubMed Central PMCID: PMC6311367.

2. Tansey MG, Romero-Ramos M. Immune system responses in Parkinson’s disease: Early and dynamic. Eur J Neurosci. 2019 Feb 1;49(3):364–83. 10.1111/ejn.14290.

3. McGeer PL, Itagaki S, Boyes BE, McGeer EG. Reactive microglia are positive for HLA-DR in the substantia nigra of Parkinson’s and Alzheimer’s disease brains. Neurology. 1988 Aug 1;38(8):1285–1285. doi:10.1212/WNL.38.8.1285

4. Smajić S, Prada-Medina CA, Landoulsi Z, Ghelfi J, Delcambre S, Dietrich C, et al. Single-cell sequencing of human midbrain reveals glial activation and a Parkinson-specific neuronal state. Brain. 2022 Mar 1;145(3):964–78. doi:10.1093/brain/awab446

5. Harms AS, Cao S, Rowse AL, Thome AD, Li X, Mangieri LR, et al. MHCII Is Required for α-Synuclein-Induced Activation of Microglia, CD4 T Cell Proliferation, and Dopaminergic Neurodegeneration. J Neurosci. 2013 Jun 5;33(23):9592–600. doi:10.1523/JNEUROSCI.5610-12.2013 PubMed PMID: 23739956.

6. Sulzer D, Alcalay RN, Garretti F, Cote L, Kanter E, Agin-Liebes J, et al. T cells from patients with Parkinson’s disease recognize α-synuclein peptides. Nature. 2017 Jun;546(7660):656–61. doi:10.1038/nature22815

7. Tansey MG, Wallings RL, Houser MC, Herrick MK, Keating CE, Joers V. Inflammation and immune dysfunction in Parkinson disease. Nat Rev Immunol. 2022 Nov;22(11):657–73. doi:10.1038/s41577-022-00684-6

8. Vilariño-Güell C, Wider C, Ross OA, Dachsel JC, Kachergus JM, Lincoln SJ, et al. VPS35 Mutations in Parkinson Disease. Am J Hum Genet. 2011 Jul 15;89(1):162–7. doi:10.1016/j.ajhg.2011.06.001 PubMed PMID: 21763482.

9. Zimprich A, Benet-Pagès A, Struhal W, Graf E, Eck SH, Offman MN, et al. A Mutation in VPS35, Encoding a Subunit of the Retromer Complex, Causes Late-Onset Parkinson Disease. Am J Hum Genet. 2011 Jul 15;89(1):168–75. doi:10.1016/j.ajhg.2011.06.008 PubMed PMID: 21763483.

10. Williams ET, Chen X, Moore DJ. VPS35, the Retromer Complex and Parkinson’s Disease. J Park Dis. 2017;7(2):219–33. doi:10.3233/JPD-161020 PubMed PMID: 28222538; PubMed Central PMCID: PMC5438477.

11. Burd C, Cullen PJ. Retromer: A Master Conductor of Endosome Sorting. Cold Spring Harb Perspect Biol. 2014 Feb 1;6(2):a016774. doi:10.1101/cshperspect.a016774 PubMed PMID: 24492709.

12. Seaman MNJ, Michael McCaffery J, Emr SD. A Membrane Coat Complex Essential for Endosome-to-Golgi Retrograde Transport in Yeast. J Cell Biol. 1998 Aug 10;142(3):665–81. doi:10.1083/jcb.142.3.665

13. Follett J, Norwood SJ, Hamilton NA, Mohan M, Kovtun O, Tay S, et al. The Vps35 D620N mutation linked to Parkinson’s disease disrupts the cargo sorting function of retromer. Traffic. 2014 Feb;15(2):230–44. doi:10.1111/tra.12136 PubMed PMID: 24152121.

14. McGough IJ, Steinberg F, Jia D, Barbuti PA, McMillan KJ, Heesom KJ, et al. Retromer binding to FAM21 and the WASH complex is perturbed by the Parkinson disease-linked VPS35(D620N) mutation. Curr Biol CB. 2014 Jul 21;24(14):1670–6. doi:10.1016/j.cub.2014.06.024 PubMed PMID: 24980502; PubMed Central PMCID: PMC4110399.

15. Mir R, Tonelli F, Lis P, Macartney T, Polinski NK, Martinez TN, et al. The Parkinson’s disease VPS35[D620N] mutation enhances LRRK2-mediated Rab protein phosphorylation in mouse and human. Biochem J. 2018 Jun 6;475(11):1861–83. doi:10.1042/BCJ20180248 PubMed PMID: 29743203; PubMed Central PMCID: PMC5989534.

16. Ren X, Yao L, Wang Y, Mei L, Xiong WC. Microglial VPS35 deficiency impairs Aβ phagocytosis and Aβ-induced disease-associated microglia, and enhances Aβ associated pathology. J Neuroinflammation. 2022 Mar 2;19(1):61. doi:10.1186/s12974-022-02422-0

17. Marschallinger J, Iram T, Zardeneta M, Lee SE, Lehallier B, Haney MS, et al. Lipid droplet accumulating microglia represent a dysfunctional and pro-inflammatory state in the aging brain. Nat Neurosci. 2020 Feb;23(2):194–208. doi:10.1038/s41593-019-0566-1 PubMed PMID: 31959936; PubMed Central PMCID: PMC7595134.

18. Liang Y, Chang T, Yan L, Li J, Zhang Y, Ding J, et al. VPS35 Regulates Microglial Lipid Droplet Accumulation in Parkinson’s Disease via Rab7. Glia. 2026 Sep 1;74(9):e70203. doi:10.1002/glia.70203

19. Manders L, Heyninck T, Imberechts D, Holst B, Krüger R, Vandenberghe W. VPS35 mutation inhibits PINK1/parkin-mediated mitophagy via increased LRRK2 kinase activity. Brain J Neurol. 2026 Jul 7;149(7):2363–79. doi:10.1093/brain/awaf414 PubMed PMID: 41164908; PubMed Central PMCID: PMC13337223.

20. Hanss Z, Larsen SB, Antony P, Mencke P, Massart F, Jarazo J, et al. Mitochondrial and Clearance Impairment in p.D620N VPS35 Patient-Derived Neurons. Mov Disord Off J Mov Disord Soc. 2021 Mar;36(3):704–15. doi:10.1002/mds.28365 PubMed PMID: 33142012; PubMed Central PMCID: PMC8048506.

21. Larsen SB, Hanss Z, Cruciani G, Massart F, Barbuti PA, Mellick G, et al. Induced pluripotent stem cell line (LCSBi001-A) derived from a patient with Parkinson’s disease carrying the p.D620N mutation in VPS35. Stem Cell Res. 2020 May;45:101776. doi:10.1016/j.scr.2020.101776 PubMed PMID: 32387898.

22. Boumpoureka I, Gorgogietas V, Petkovski E, Massart F, Mellick GD, Krüger R. Generation of two isogenic control iPSC lines (LCSBi001-A-2 and LCSBi001-A-3) from a Parkinson’s disease patient line (LCSBi001-A) carrying the pathogenic VPS35 p.D620N mutation. Stem Cell Res. 2026 Apr;92:103944. doi:10.1016/j.scr.2026.103944 PubMed PMID: 41722369.

23. Booth HDE, Wessely F, Connor-Robson N, Rinaldi F, Vowles J, Browne C, et al. RNA sequencing reveals MMP2 and TGFB1 downregulation in LRRK2 G2019S Parkinson’s iPSC-derived astrocytes. Neurobiol Dis. 2019 Sep;129:56–66. doi:10.1016/j.nbd.2019.05.006 PubMed PMID: 31085228.

24. Haenseler W, Sansom SN, Buchrieser J, Newey SE, Moore CS, Nicholls FJ, et al. A Highly Efficient Human Pluripotent Stem Cell Microglia Model Displays a Neuronal-Co-culture-Specific Expression Profile and Inflammatory Response. Stem Cell Rep. 2017 Jun 6;8(6):1727–42. doi:10.1016/j.stemcr.2017.05.017 PubMed PMID: 28591653; PubMed Central PMCID: PMC5470330.

25. van Wilgenburg B, Browne C, Vowles J, Cowley SA. Efficient, long term production of monocyte-derived macrophages from human pluripotent stem cells under partly-defined and fully-defined conditions. PloS One. 2013;8(8):e71098. doi:10.1371/journal.pone.0071098 PubMed PMID: 23951090; PubMed Central PMCID: PMC3741356.

26. Martinez A, Hériché JK, Calvo M, Tischer C, Otxoa-de-Amezaga A, Pedragosa J, et al. Characterization of microglia behaviour in healthy and pathological conditions with image analysis tools. Open Biol. 2023 Jan;13(1):220200. doi:10.1098/rsob.220200 PubMed PMID: 36629019; PubMed Central PMCID: PMC9832574.

27. Kolberg L, Raudvere U, Kuzmin I, Adler P, Vilo J, Peterson H. g:Profiler-interoperable web service for functional enrichment analysis and gene identifier mapping (2023 update). Nucleic Acids Res. 2023 Jul 5;51(W1):W207–12. doi:10.1093/nar/gkad347 PubMed PMID: 37144459; PubMed Central PMCID: PMC10320099.

28. Dobin A, Davis CA, Schlesinger F, Drenkow J, Zaleski C, Jha S, et al. STAR: ultrafast universal RNA-seq aligner. Bioinformatics. 2013 Jan 1;29(1):15–21. doi:10.1093/bioinformatics/bts635 PubMed PMID: 23104886; PubMed Central PMCID: PMC3530905.

29. Ge SX, Son EW, Yao R. iDEP: an integrated web application for differential expression and pathway analysis of RNA-Seq data. BMC Bioinformatics. 2018 Dec 19;19(1):534. doi:10.1186/s12859-018-2486-6 PubMed PMID: 30567491; PubMed Central PMCID: PMC6299935.

30. Love MI, Huber W, Anders S. Moderated estimation of fold change and dispersion for RNA-seq data with DESeq2. Genome Biol. 2014;15(12):550. doi:10.1186/s13059-014-0550-8 PubMed PMID: 25516281; PubMed Central PMCID: PMC4302049.

31. Lord SJ, Velle KB, Mullins RD, Fritz-Laylin LK. SuperPlots: Communicating reproducibility and variability in cell biology. J Cell Biol. 2020 Jun 1;219(6):e202001064. doi:10.1083/jcb.202001064 PubMed PMID: 32346721; PubMed Central PMCID: PMC7265319.

32. Kadgien CA, Kamesh A, Milnerwood AJ. Endosomal traffic and glutamate synapse activity are increased in VPS35 D620N mutant knock-in mouse neurons, and resistant to LRRK2 kinase inhibition. Mol Brain. 2021 Sep 16;14(1):143. doi:10.1186/s13041-021-00848-w PubMed PMID: 34530877; PubMed Central PMCID: PMC8447518.

33. Thévenet J, Pescini Gobert R, Hooft van Huijsduijnen R, Wiessner C, Sagot YJ. Regulation of LRRK2 expression points to a functional role in human monocyte maturation. PloS One. 2011;6(6):e21519. doi:10.1371/journal.pone.0021519 PubMed PMID: 21738687; PubMed Central PMCID: PMC3124520.

34. Gardet A, Benita Y, Li C, Sands BE, Ballester I, Stevens C, et al. LRRK2 is involved in the IFN-gamma response and host response to pathogens. J Immunol. 2010 Nov 1;185(9):5577–85. doi:10.4049/jimmunol.1000548 PubMed PMID: 20921534; PubMed Central PMCID: PMC3156100.

35. Hughes LP, Wallings RL, Agin-Liebes J, Alcalay RN, Garrido A, Tansey MG, et al. Interferon gamma stimulates coordinated changes in LRRK2, GCase, and cathepsin activities in idiopathic and genetic Parkinson’s disease monocytes. Npj Park Dis. 2025 Nov 26;11(1):337. doi:10.1038/s41531-025-01185-8

36. Saraiva M, O’Garra A. The regulation of IL-10 production by immune cells. Nat Rev Immunol. 2010 Mar;10(3):170–81. doi:10.1038/nri2711 PubMed PMID: 20154735.

37. Saraiva M, Vieira P, O’Garra A. Biology and therapeutic potential of interleukin-10. J Exp Med. 2019 Oct 14;217(1):e20190418. doi:10.1084/jem.20190418 PubMed PMID: 31611251; PubMed Central PMCID: PMC7037253.

38. Qin XY, Zhang SP, Cao C, Loh YP, Cheng Y. Aberrations in Peripheral Inflammatory Cytokine Levels in Parkinson Disease: A Systematic Review and Meta-analysis. JAMA Neurol. 2016 Nov 1;73(11):1316–24. doi:10.1001/jamaneurol.2016.2742

39. Deng IB, Follett J, Sharp RC, Mamais A, Xoy L, Yu F, et al. Vps35 p.D620N causes Lrrk2 kinase hyperactivity, chronic microglial activation and inflammation | bioRxiv. 2026. doi:10.64898/2026.03.09.710482v2

40. Cui Y, Yang Z, Flores-Rodriguez N, Follett J, Ariotti N, Wall AA, et al. Formation of retromer transport carriers is disrupted by the Parkinson disease-linked Vps35 D620N variant. Traffic. 2021 Apr 1;22(4):123–36. doi:10.1111/tra.12779

41. Graham DB, Osborne DG, Piotrowski JT, Gomez TS, Gmyrek GB, Akilesh HM, et al. Dendritic Cells Utilize the Evolutionarily Conserved WASH and Retromer Complexes to Promote MHCII Recycling and Helper T Cell Priming. PLOS ONE. 2014 Jun 2;9(6):e98606. doi:10.1371/journal.pone.0098606

42. Mecozzi VJ, Berman DE, Simoes S, Vetanovetz C, Awal MR, Patel VM, et al. Pharmacological chaperones stabilize retromer to limit APP processing. Nat Chem Biol. 2014 Jun;10(6):443–9. doi:10.1038/nchembio.1508 PubMed PMID: 24747528; PubMed Central PMCID: PMC4076047.

43. Ahmadi Rastegar D, Hughes LP, Perera G, Keshiya S, Zhong S, Gao J, et al. Effect of LRRK2 protein and activity on stimulated cytokines in human monocytes and macrophages. NPJ Park Dis. 2022 Mar 28;8:34. doi:10.1038/s41531-022-00297-9 PubMed PMID: 35347144; PubMed Central PMCID: PMC8960803.

44. Bu M, Follett J, Deng I, Tatarnikov I, Wall S, Guenther D, et al. Inhibition of LRRK2 kinase activity rescues deficits in striatal dopamine physiology in VPS35 p.D620N knock-in mice. NPJ Park Dis. 2023 Dec 18;9(1):167. doi:10.1038/s41531-023-00609-7 PubMed PMID: 38110354; PubMed Central PMCID: PMC10728137.

45. Hamza TH, Zabetian CP, Tenesa A, Laederach A, Montimurro J, Yearout D, et al. Common genetic variation in the HLA region is associated with late-onset sporadic Parkinson’s disease. Nat Genet. 2010 Sep;42(9):781–5. doi:10.1038/ng.642

46. Ohtonen S, Giudice L, Jäntti H, Fazaludeen MF, Shakirzyanova A, Gómez-Budia M, et al. Human iPSC-derived microglia carrying the LRRK2-G2019S mutation show a Parkinson’s disease related transcriptional profile and function. Sci Rep. 2023 Dec 13;13:22118. doi:10.1038/s41598-023-49294-9 PubMed PMID: 38092815; PubMed Central PMCID: PMC10719377.

47. Mazzulli JR, Xu YH, Sun Y, Knight AL, McLean PJ, Caldwell GA, et al. Gaucher disease glucocerebrosidase and α-synuclein form a bidirectional pathogenic loop in synucleinopathies. Cell. 2011 Jul 8;146(1):37–52. doi:10.1016/j.cell.2011.06.001 PubMed PMID: 21700325; PubMed Central PMCID: PMC3132082.

48. Gan-Or Z, Ozelius LJ, Bar-Shira A, Saunders-Pullman R, Mirelman A, Kornreich R, et al. The p.L302P mutation in the lysosomal enzyme gene SMPD1 is a risk factor for Parkinson disease. Neurology. 2013 Apr 23;80(17):1606–10. doi:10.1212/WNL.0b013e31828f180e PubMed PMID: 23535491; PubMed Central PMCID: PMC3662322.

49. Chang D, Nalls MA, Hallgrímsdóttir IB, Hunkapiller J, van der Brug M, Cai F, et al. A meta-analysis of genome-wide association studies identifies 17 new Parkinson’s disease risk loci. Nat Genet. 2017 Oct;49(10):1511–6. doi:10.1038/ng.3955 PubMed PMID: 28892059; PubMed Central PMCID: PMC5812477.

50. Peng YF, Chen SJ, Li JL, Lin CH, Kuo CH. Dysregulated metabolism of ceramides and glycosphingolipids in Parkinson’s disease. J Lipid Res. 2026 Jan 1;67(1). doi:10.1016/j.jlr.2025.100955 PubMed PMID: 41354321.

51. Perry VH, Holmes C. Microglial priming in neurodegenerative disease. Nat Rev Neurol. 2014 Apr;10(4):217–24. doi:10.1038/nrneurol.2014.38

52. Paolicelli RC, Sierra A, Stevens B, Tremblay ME, Aguzzi A, Ajami B, et al. Microglia states and nomenclature: A field at its crossroads. Neuron. 2022 Nov 2;110(21):3458–83. doi:10.1016/j.neuron.2022.10.020 PubMed PMID: 36327895.

