## Supplementary figures and images for "Parkinson’s disease-associated VPS35 D620N alters antigen-presentation machinery, inflammatory responses, and lipid homeostasis in human iPSC-derived microglia"

### Supplementary Figure 1

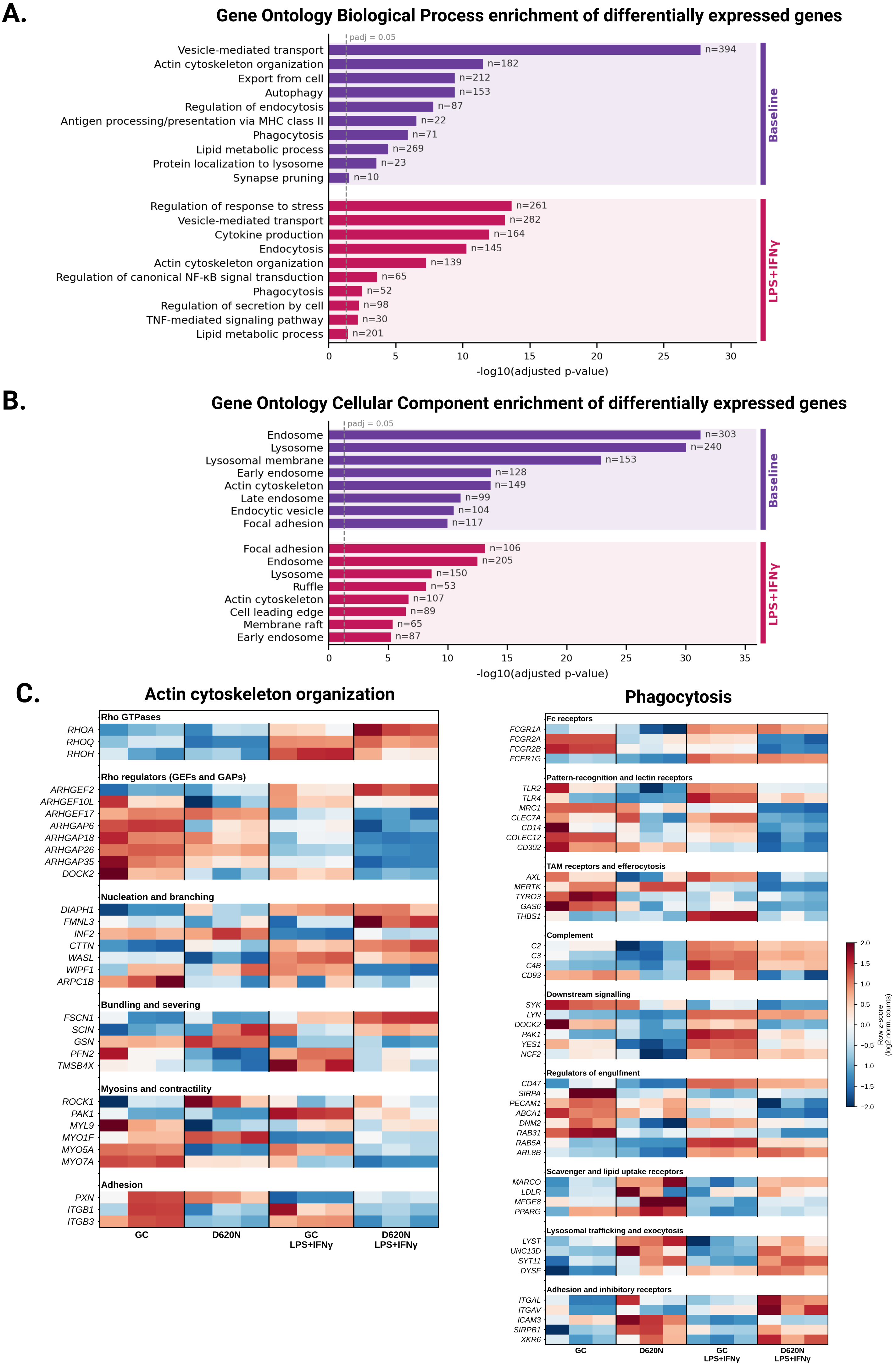

A.
Gene Ontology Biological Process enrichment of differentially expressed genes
padj = 0.05
Baseline
Vesicle-mediated transport n=394
Actin cytoskeleton organization n=182
Export from cell n=212
Autophagy n=153
Regulation of endocytosis n=87
Antigen processing/presentation via MHC class II n=22
Phagocytosis n=71
Lipid metabolic process n=269
Protein localization to lysosome n=23
Synapse pruning n=10
LPS+IFNγ
Regulation of response to stress n=261
Vesicle-mediated transport n=282
Cytokine production n=164
Endocytosis n=145
Actin cytoskeleton organization n=139
Regulation of canonical NF-κB signal transduction n=65
Phagocytosis n=52
Regulation of secretion by cell n=98
TNF-mediated signaling pathway n=30
Lipid metabolic process n=201
0 5 10 15 20 25 30
-log10(adjusted p-value)
B.
Gene Ontology Cellular Component enrichment of differentially expressed genes
padj = 0.05
Baseline
Endosome n=303
Lysosome n=240
Lysosomal membrane n=153
Early endosome n=128
Actin cytoskeleton n=149
Late endosome n=99
Endocytic vesicle n=104
Focal adhesion n=117
LPS+IFNγ
Focal adhesion n=106
Endosome n=205
Lysosome n=150
Ruffle n=53
Actin cytoskeleton n=107
Cell leading edge n=89
Membrane raft n=65
Early endosome n=87
0 5 10 15 20 25 30 35
-log10(adjusted p-value)
C.
Actin cytoskeleton organization
Rho GTPases
RHOA
RHOQ
RHOH
Rho regulators (GEFs and GAPs)
ARHGEF2
ARHGEF10L
ARHGEF17
ARHGAP6
ARHGAP18
ARHGAP26
ARHGAP35
DOCK2
Nucleation and branching
DIAPH1
FMNL3
INF2
CTTN
WASL
WIPF1
ARPC1B
Bundling and severing
FSCN1
SCIN
GSN
PFN2
TMSB4X
Myosins and contractility
ROCK1
PAK1
MYL9
MYO1F
MYO5A
MYO7A
Adhesion
PXN
ITGB1
ITGB3
GC
D620N
GC LPS+IFNγ
D620N LPS+IFNγ
Phagocytosis
Fc receptors
FCGR1A
FCGR2A
FCGR2B
FCER1G
Pattern-recognition and lectin receptors
TLR2
TLR4
MRC1
CLEC7A
CD14
COLEC12
CD302
TAM receptors and efferocytosis
AXL
MERTK
TYRO3
GAS6
THBS1
Complement
C2
C3
C4B
CD93
Downstream signalling
SYK
LYN
DOCK2
PAK1
YES1
NCF2
Regulators of engulfment
CD47
SIRPA
PECAM1
ABCA1
DNM2
RAB31
RAB5A
ARL8B
Scavenger and lipid uptake receptors
MARCO
LDLR
MFGE8
PPARG
Lysosomal trafficking and exocytosis
LYST
UNC13D
SYT11
DYSF
Adhesion and inhibitory receptors
ITGAL
ITGAV
ICAM3
SIRPB1
XKR6
GC
D620N
GC LPS+IFNγ
D620N LPS+IFNγ
2.0
1.5
1.0
0.5
0.0
−0.5
−1.0
−1.5
−2.0
Row z-score (log2 norm. counts)

### Supplementary Figure 2

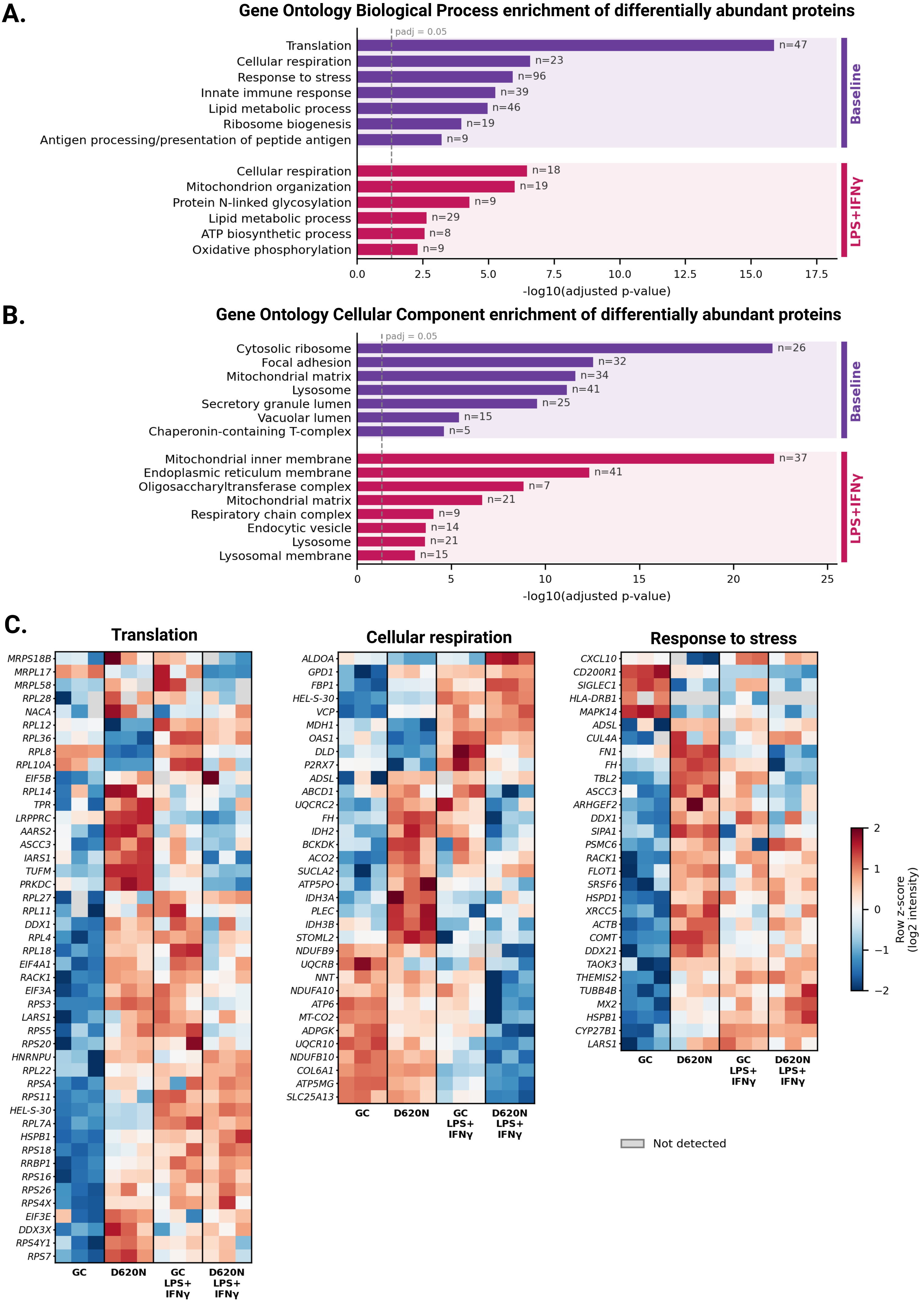


A.
Gene Ontology Biological Process enrichment of differentially abundant proteins
padj = 0.05
Translation n=47
Cellular respiration n=23
Response to stress n=96
Innate immune response n=39
Lipid metabolic process n=46
Ribosome biogenesis n=19
Antigen processing/presentation of peptide antigen n=9
Baseline
Cellular respiration n=18
Mitochondrion organization n=19
Protein N-linked glycosylation n=9
Lipid metabolic process n=29
ATP biosynthetic process n=8
Oxidative phosphorylation n=9
LPS+IFNγ
0.0 2.5 5.0 7.5 10.0 12.5 15.0 17.5
-log10(adjusted p-value)
B.
Gene Ontology Cellular Component enrichment of differentially abundant proteins
padj = 0.05
Cytosolic ribosome n=26
Focal adhesion n=32
Mitochondrial matrix n=34
Lysosome n=41
Secretory granule lumen n=25
Vacuolar lumen n=15
Chaperonin-containing T-complex n=5
Baseline
Mitochondrial inner membrane n=37
Endoplasmic reticulum membrane n=41
Oligosaccharyltransferase complex n=7
Mitochondrial matrix n=21
Respiratory chain complex n=9
Endocytic vesicle n=14
Lysosome n=21
Lysosomal membrane n=15
LPS+IFNγ
0 5 10 15 20 25
-log10(adjusted p-value)
C.
Translation
MRPS18B
MRPL17
MRPL58
RPL28
NACA
RPL12
RPL36
RPL8
RPL10A
EIF5B
RPL14
TPR
LRPPRC
AARS2
ASCC3
IARS1
TUFM
PRKDC
RPL27
RPL11
DDX1
RPL4
RPL18
EIF4A1
RACK1
EIF3A
RPS3
LARS1
RPS5
RPS20
HNRNPU
RPL22
RPSA
RPS11
HEL-S-30
RPL7A
HSPB1
RPS18
RRBP1
RPS16
RPS26
RPS4X
EIF3E
DDX3X
RPS4Y1
RPS7
GC
D620N
GC LPS+ IFNγ
D620N LPS+ IFNγ
Cellular respiration
ALDOA
GPD1
FBP1
HEL-S-30
VCP
MDH1
OAS1
DLD
P2RX7
ADSL
ABCD1
UQCRC2
FH
IDH2
BCKDK
ACO2
SUCLA2
ATP5PO
IDH3A
PLEC
IDH3B
STOML2
NDUFB9
UQCRB
NNT
NDUFA10
ATP6
MT-CO2
ADPGK
UQCR10
NDUFB10
COL6A1
ATP5MG
SLC25A13
GC
D620N
GC LPS+ IFNγ
D620N LPS+ IFNγ
Response to stress
CXCL10
CD200R1
SIGLEC1
HLA-DRB1
MAPK14
ADSL
CUL4A
FN1
FH
TBL2
ASCC3
ARHGEF2
DDX1
SIPA1
PSMC6
RACK1
FLOT1
SRSF6
HSPD1
XRCC5
ACTB
COMT
DDX21
TAOK3
THEMIS2
TUBB4B
MX2
HSPB1
CYP27B1
LARS1
GC
D620N
GC LPS+ IFNγ
D620N LPS+ IFNγ
Not detected
2
1
0
−1
−2
Row z-score (log2 intensity)

### Supplementary Figure 3

**A.**

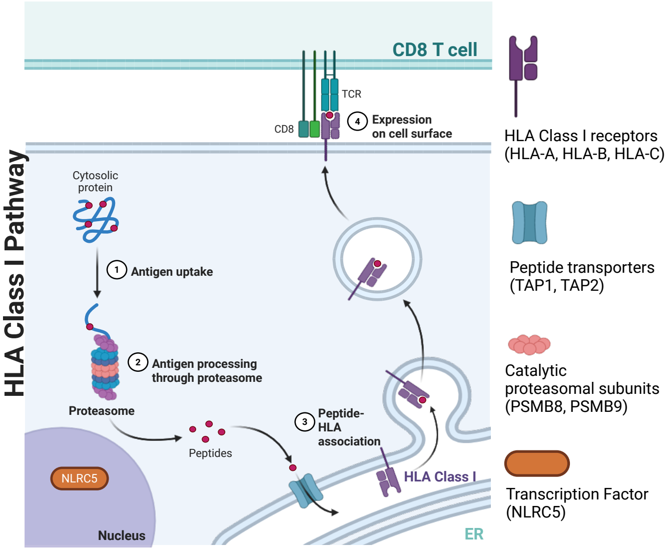

HLA Class I Pathway
CD8 T cell
TCR
CD8
4 Expression on cell surface
Cytosolic protein
1 Antigen uptake
2 Antigen processing through proteasome
Proteasome
Peptides
3 Peptide-HLA association
HLA Class I
NLRC5
Nucleus
ER
HLA Class I receptors (HLA-A, HLA-B, HLA-C)
Peptide transporters (TAP1, TAP2)
Catalytic proteasomal subunits (PSMB8, PSMB9)
Transcription Factor (NLRC5)


**B.**

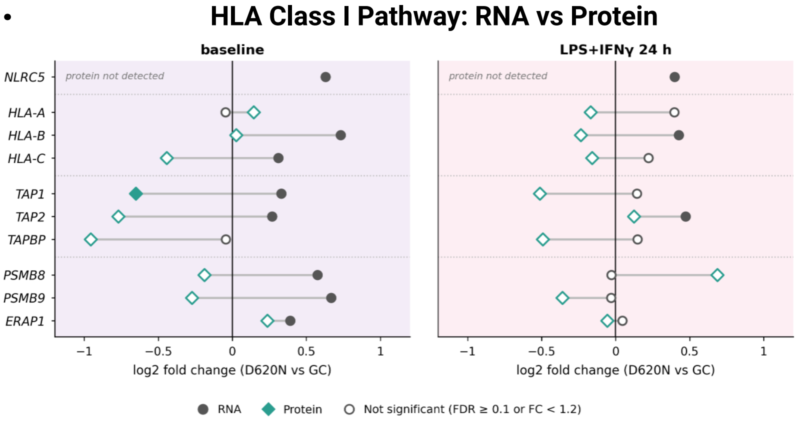

HLA Class I Pathway: RNA vs Protein
baseline
LPS+IFNγ 24 h
protein not detected
protein not detected
NLRC5
HLA-A
HLA-B
HLA-C
TAP1
TAP2
TAPBP
PSMB8
PSMB9
ERAP1
−1 −0.5 0 0.5 1
log2 fold change (D620N vs GC)
−1 −0.5 0 0.5 1
log2 fold change (D620N vs GC)
RNA
Protein
Not significant (FDR ≥ 0.1 or FC < 1.2)


**C.**

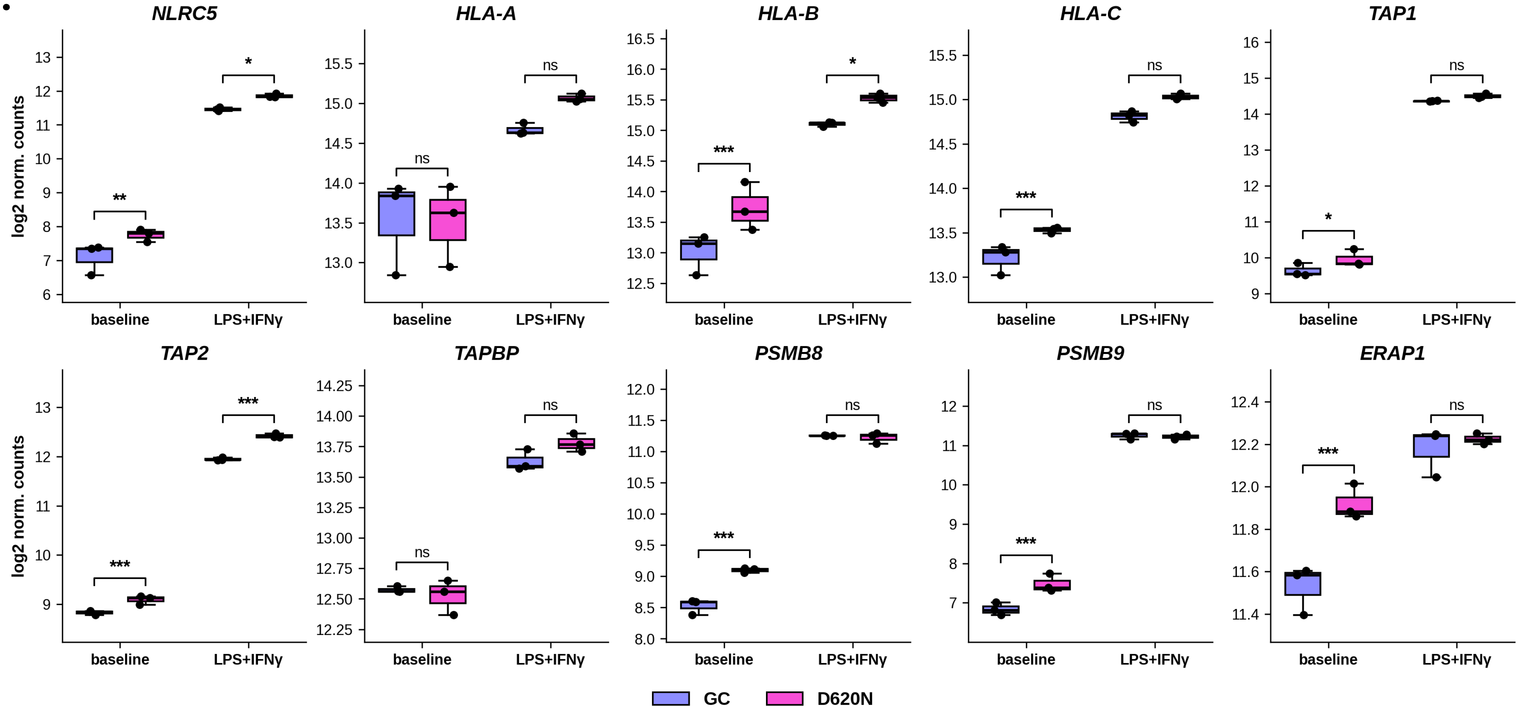

NLRC5
log2 norm. counts
13 12 11 10 9 8 7 6
** *
baseline LPS+IFNγ
HLA-A
15.5 15.0 14.5 14.0 13.5 13.0
ns ns
baseline LPS+IFNγ
HLA-B
16.5 16.0 15.5 15.0 14.5 14.0 13.5 13.0 12.5
*** *
baseline LPS+IFNγ
HLA-C
15.5 15.0 14.5 14.0 13.5 13.0
*** ns
baseline LPS+IFNγ
TAP1
16 15 14 13 12 11 10 9
* ns
baseline LPS+IFNγ
TAP2
log2 norm. counts
13 12 11 10 9
*** ***
baseline LPS+IFNγ
TAPBP
14.25 14.00 13.75 13.50 13.25 13.00 12.75 12.50 12.25
ns ns
baseline LPS+IFNγ
PSMB8
12.0 11.5 11.0 10.5 10.0 9.5 9.0 8.5 8.0
*** ns
baseline LPS+IFNγ
PSMB9
12 11 10 9 8 7
*** ns
baseline LPS+IFNγ
ERAP1
12.4 12.2 12.0 11.8 11.6 11.4
*** ns
baseline LPS+IFNγ
GC
D620N

### Supplementary Figure 4

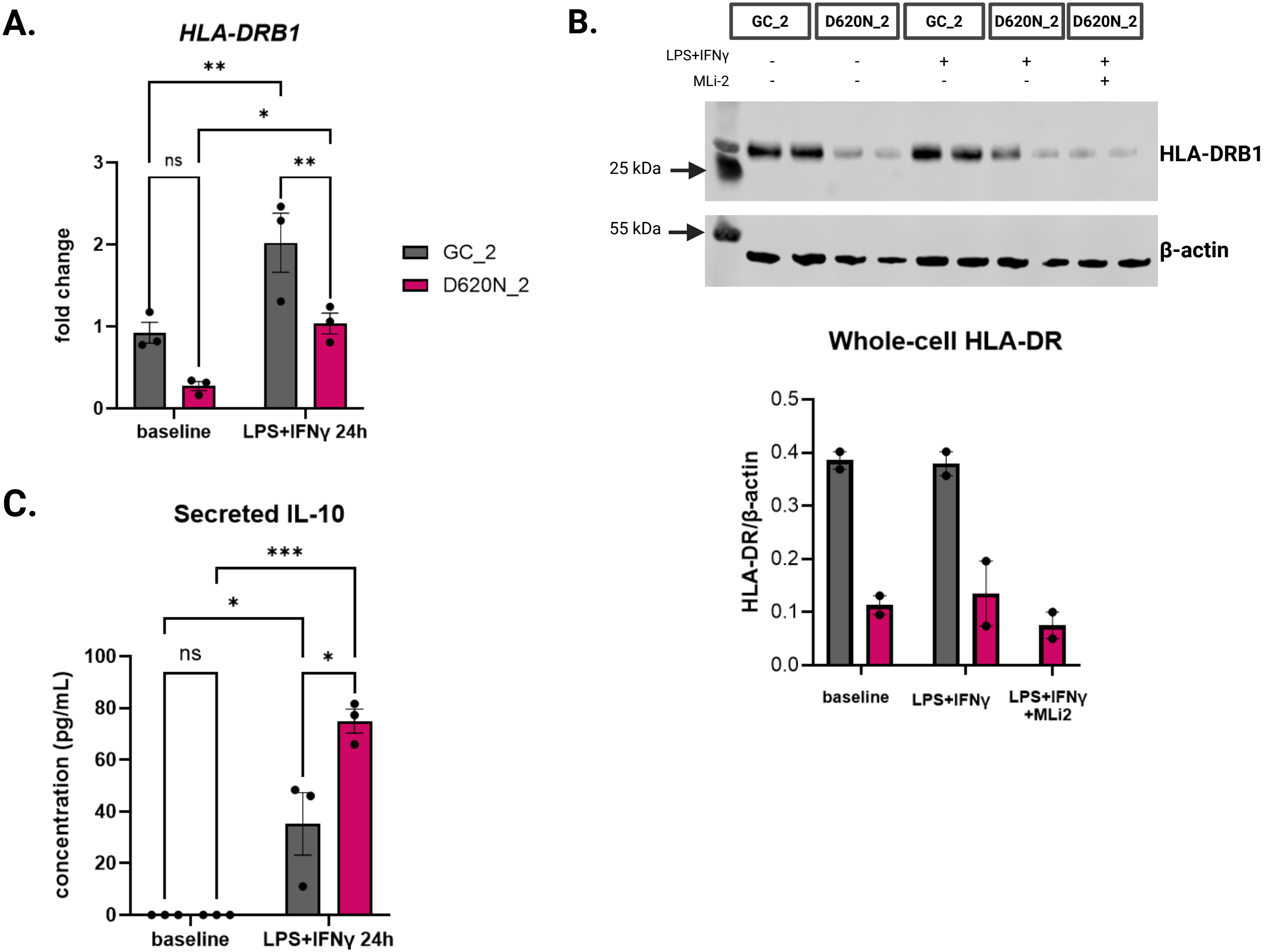


A.
HLA-DRB1
**
*
ns
**
fold change
3
2
1
0
baseline
LPS+IFNγ 24h
GC_2
D620N_2
B.
GC_2
D620N_2
GC_2
D620N_2
D620N_2
LPS+IFNγ - - + + +
MLi-2 - - - - +
25 kDa
HLA-DRB1
55 kDa
β-actin
Whole-cell HLA-DR
HLA-DR/β-actin
0.5
0.4
0.3
0.2
0.1
0.0
baseline
LPS+IFNγ
LPS+IFNγ +MLi2
C.
Secreted IL-10
***
*
ns
*
concentration (pg/mL)
100
80
60
40
20
0
baseline
LPS+IFNγ 24h

### Supplementary Figure 5

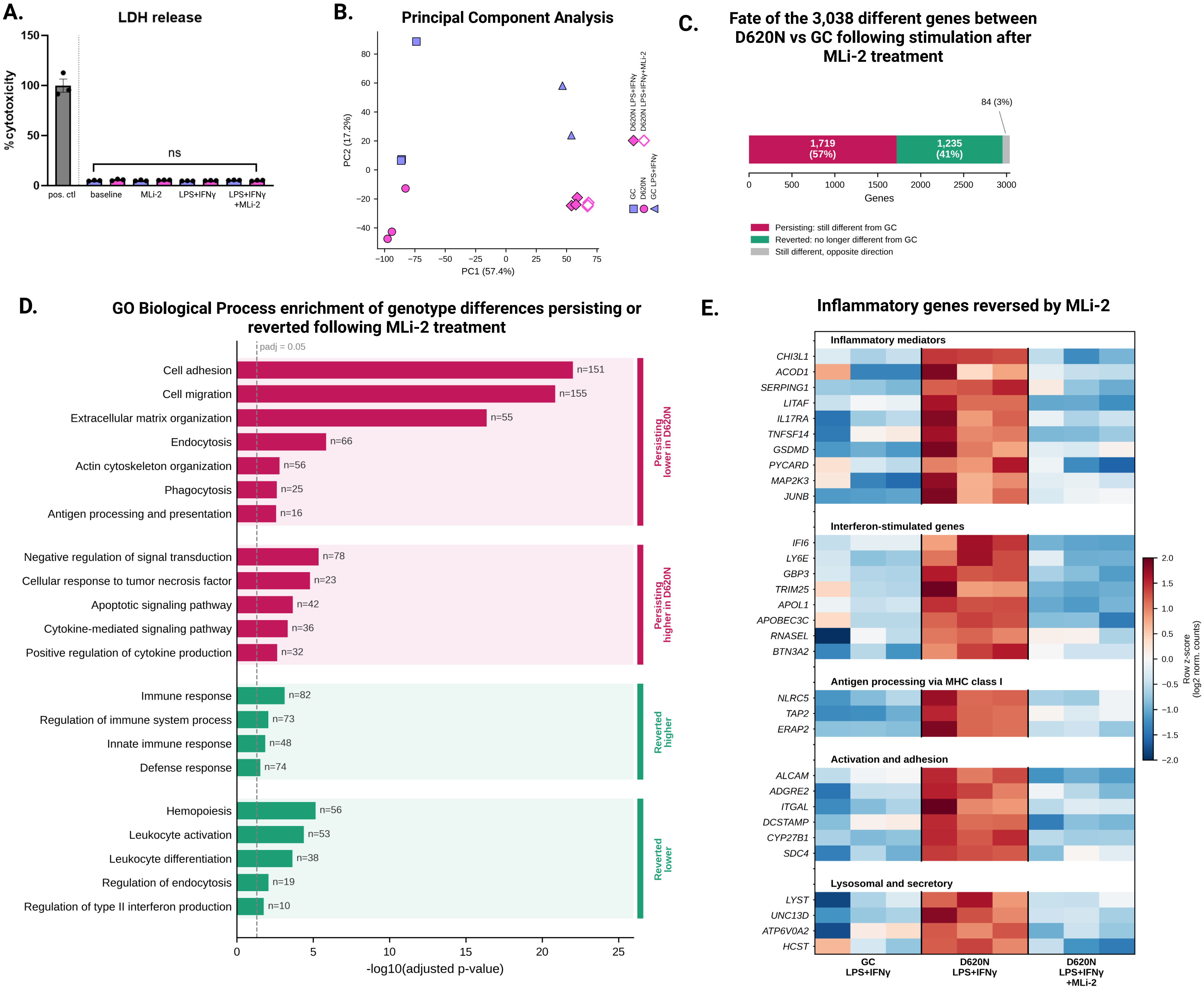

A.
LDH release
%cytotoxicity
150
100
50
0
ns
pos. ctl
baseline
MLi-2
LPS+IFNγ
LPS+IFNγ +MLi-2

B.
Principal Component Analysis
PC2 (17.2%)
80
60
40
20
0
−20
−40
−100
−75
−50
−25
0
25
50
75
PC1 (57.4%)
D620N LPS+IFNγ
D620N LPS+IFNγ+MLi-2
GC
D620N
GC LPS+IFNγ

C.
Fate of the 3,038 different genes between D620N vs GC following stimulation after MLi-2 treatment
84 (3%)
1,719 (57%)
1,235 (41%)
0
500
1000
1500
2000
2500
3000
Genes
Persisting: still different from GC
Reverted: no longer different from GC
Still different, opposite direction

D.
GO Biological Process enrichment of genotype differences persisting or reverted following MLi-2 treatment
padj = 0.05
Cell adhesion n=151
Cell migration n=155
Extracellular matrix organization n=55
Endocytosis n=66
Actin cytoskeleton organization n=56
Phagocytosis n=25
Antigen processing and presentation n=16
Persisting lower in D620N
Negative regulation of signal transduction n=78
Cellular response to tumor necrosis factor n=23
Apoptotic signaling pathway n=42
Cytokine-mediated signaling pathway n=36
Positive regulation of cytokine production n=32
Persisting higher in D620N
Immune response n=82
Regulation of immune system process n=73
Innate immune response n=48
Defense response n=74
Reverted higher
Hemopoiesis n=56
Leukocyte activation n=53
Leukocyte differentiation n=38
Regulation of endocytosis n=19
Regulation of type II interferon production n=10
Reverted lower
0
5
10
15
20
25
-log10(adjusted p-value)

E.
Inflammatory genes reversed by MLi-2
Inflammatory mediators
CHI3L1
ACOD1
SERPING1
LITAF
IL17RA
TNFSF14
GSDMD
PYCARD
MAP2K3
JUNB
Interferon-stimulated genes
IFI6
LY6E
GBP3
TRIM25
APOL1
APOBEC3C
RNASEL
BTN3A2
Antigen processing via MHC class I
NLRC5
TAP2
ERAP2
Activation and adhesion
ALCAM
ADGRE2
ITGAL
DCSTAMP
CYP27B1
SDC4
Lysosomal and secretory
LYST
UNC13D
ATP6V0A2
HCST
GC LPS+IFNγ
D620N LPS+IFNγ
D620N LPS+IFNγ +MLi-2
2.0
1.5
1.0
0.5
0.0
−0.5
−1.0
−1.5
−2.0
Row z-score (log2 norm. counts)

### Supplementary Figure 6

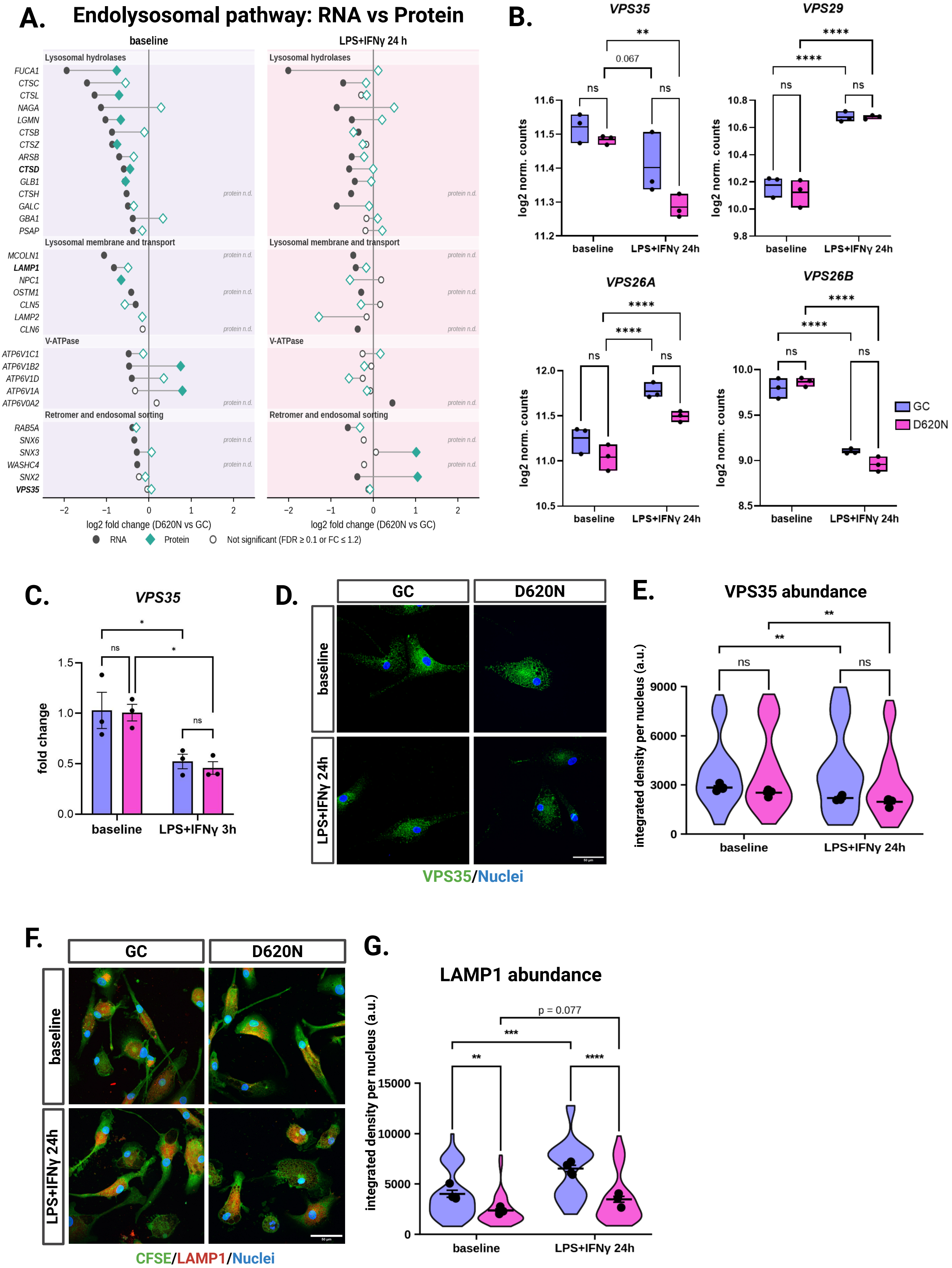

A. Endolysosomal pathway: RNA vs Protein
baseline
LPS+IFNγ 24 h
Lysosomal hydrolases
Lysosomal hydrolases
FUCA1
CTSC
CTSL
NAGA
LGMN
CTSB
CTSZ
ARSB
CTSD
GLB1
CTSH
protein n.d.
protein n.d.
GALC
GBA1
PSAP
Lysosomal membrane and transport
Lysosomal membrane and transport
MCOLN1
protein n.d.
protein n.d.
LAMP1
NPC1
OSTM1
protein n.d.
protein n.d.
CLN5
LAMP2
CLN6
protein n.d.
protein n.d.
V-ATPase
V-ATPase
ATP6V1C1
ATP6V1B2
ATP6V1D
ATP6V1A
ATP6V0A2
protein n.d.
protein n.d.
Retromer and endosomal sorting
Retromer and endosomal sorting
RAB5A
SNX6
protein n.d.
protein n.d.
SNX3
WASHC4
protein n.d.
protein n.d.
SNX2
VPS35
−2 −1 0 1 2
−2 −1 0 1 2
log2 fold change (D620N vs GC)
log2 fold change (D620N vs GC)
RNA
Protein
Not significant (FDR ≥ 0.1 or FC ≤ 1.2)
B.
VPS35
**
0.067
ns
ns
log2 norm. counts
11.6
11.5
11.4
11.3
11.2
baseline
LPS+IFNγ 24h
VPS29
****
****
ns
ns
log2 norm. counts
10.8
10.6
10.4
10.2
10.0
9.8
baseline
LPS+IFNγ 24h
VPS26A
****
****
ns
ns
log2 norm. counts
12.0
11.5
11.0
10.5
baseline
LPS+IFNγ 24h
VPS26B
****
****
ns
ns
log2 norm. counts
10.0
9.5
9.0
8.5
baseline
LPS+IFNγ 24h
GC
D620N
C.
VPS35
*
ns
*
ns
fold change
1.5
1.0
0.5
0.0
baseline
LPS+IFNγ 3h
D.
GC
D620N
baseline
LPS+IFNγ 24h
50 µm
VPS35/Nuclei
E.
VPS35 abundance
**
**
ns
ns
integrated density per nucleus (a.u.)
9000
6000
3000
0
baseline
LPS+IFNγ 24h
F.
GC
D620N
baseline
LPS+IFNγ 24h
50 µm
CFSE/LAMP1/Nuclei
G.
LAMP1 abundance
p = 0.077
***
**
****
integrated density per nucleus (a.u.)
15000
10000
5000
0
baseline
LPS+IFNγ 24h
