## Supplementary Tables 1-2 for "Parkinson’s disease-associated VPS35 D620N alters antigen-presentation machinery, inflammatory responses, and lipid homeostasis in human iPSC-derived microglia"

***Table S1****. Primary and secondary antibodies used in this study.*

| **Antibody name** | **Cat# and manufacturer** | **RRID** | **Application and dilution** |
| --- | --- | --- | --- |
| **Primary antibodies** | | | |
| Anti-HLA-DRB1 Rabbit Polyclonal Antibody | 15862-1-AP; Proteintech | RRID:AB_1639897 | WB 1:1000;  ICC 1:200 |
| Anti-RAB10 (phospho T73) Rabbit Monoclonal Antibody [MJF-R21] | ab230261; Abcam | RRID:AB_2811274 | WB 1:1000 |
| Anti-RAB10 (pan), Mouse Monoclonal Antibody, clone 605B11 | 0680-100/Rab10-605B11; nanoTools | RRID:AB_2921226 | WB 1:1000 |
| Anti-LRRK2/Dardarin, C-terminus (N241A/34), Mouse Monoclonal Antibody | 75-253; Antibodies Incorporated | RRID:AB_10675136 | WB 1:1000 |
| Anti-VPS35 (B-5) Mouse Monoclonal Antibody | sc-374372; Santa Cruz | RRID:AB_10988942 | WB 1:1000;  ICC 1:200 |
| Anti-Vinculin (E1E9V) Rabbit Monoclonal Antibody | 13901; Cell Signalling | RRID:AB_2728768 | WB 1:1000 |
| Anti-beta-Actin (8H10D10) Mouse Monoclonal Antibody | 3700; Cell Signalling | RRID:AB_2242334 | WB 1:2000 |
| NF-kappaB p65 (D14E12) Rabbit Monoclonal Antibody | 8242; Cell Signalling | RRID:AB_10859369 | ICC 1:200 |
| Anti-LAMP1 Mouse Monoclonal Antibody | H4A3; DSHB | RRID:AB_2296838 | ICC 1:200 |
| **Secondary antibodies** | | | |
| Goat anti-Rabbit IgG (H+L) Secondary Antibody, HRP | A24537; Invitrogen | RRID:AB_2536005 | WB 1:10000 |
| Goat anti-Mouse IgG (H+L) Secondary Antibody, HRP | A24524; Invitrogen | RRID:AB_2535993 | WB 1:10000 |
| Alexa Fluor 488 Goat α-Rabbit IgG (H+L) | A11034; Invitrogen | RRID:AB_2576217 | ICC 1:500 |
| Alexa Fluor 647 Goat α-Mouse IgG (H+L) | A21236; Invitrogen | RRID:AB_2535805 | ICC 1:500 |

***Table S2****. qPCR primers used in this study.*

| **Gene** | **Forward primer (5’-3’)** | **Reverse primer (5’-3’)** |
| --- | --- | --- |
| *HLA-DRB1* | GAGCAAGATGCTGAGTGGAGTC | CTGTTGGCTGAAGTCCAGAGTG |
| *CIITA* | CTACTTCAGGCAGCAGAGGAGA | GCTGTGTCTTCCGAGGAACTTC |
| *VPS35* | TGCTGATGAGCAGAGCCTTGTG | CAGTGTGAAGCGAATCCGCTGA |
| *GAPDH* | GGAGAGTGTTTCCTCGTCCC | ATGAAGGGGTCGTTGATGGC |
| *ACTB* | TCAAGATCATTGCTCCTCCTGAG | ACATCGCTGGAAGGTGGACA |
